# Temporal Dynamics of the Unfolded Protein Response Following Lanthanide-Induced Calcium Perturbation Reveal a Non-Canonical Proteostasis Restoration Response

**DOI:** 10.64898/2026.12.16.774263

**Authors:** Abhyavartin Selvam, Ajay Trinh, Nishpreet Shergill, Elise A. Eng, Adedamola S. Arojojoye, Rebecca J. Abergel

**Author notes:** Corresponding author: Rebecca J. Abergel, 4109 Etcheverry Hall, Berkeley CA 94720, USA.

## Abstract

While lanthanides (Ln^3+^) have predominantly been investigated for their optoelectronic and catalytic applications, their biological effects remain largely unexplored. Because trivalent Ln^3+^ ions mimic endogenous calcium (Ca^2+^), a central regulator of endoplasmic reticulum (ER) proteostasis via the unfolded protein response (UPR), we leveraged small variations in Ln^3+^ ionic radius to compare stress dynamics in human lung cancer cells (A549) and primary lung cells (HSAEC). We demonstrate that Ln^3+^ trigger distinct luminal Ca^2+^ surge-purge dynamics, yielding divergent, cell-type-specific fates. In A549 cancer cells, Ln^3+^ disrupt Ca^2+^ homeostasis to induce cytotoxic ER stress and apoptosis through uncontrolled protein production. Conversely, primary HSAEC cells avoid apoptosis by executing a cytoprotective Proteostasis Restoration Response (PRR) that disrupts the canonical PERK signaling cascade. Specifically, PRR inhibits eIF2α and p-eIF2α expression, halting nascent protein synthesis prior to the Integrated Stress Response (ISR) activation, which subsequently reactivates both eIF2α and p-eIF2α to maintain proteostasis. Temporal monitoring reveals that XBP1 mRNA splicing functions as the vital feedback loop in promoting PRR. Together, these findings establish a novel framework for how Ln^3+^ ions modulate ER stress, uncovering an ionic radius-dependent mechanism with both toxicological and therapeutic implications.

**Significance Statement:** Lanthanides are increasingly used in industrial applications, medical imaging, and cancer therapy, yet their effects on human cellular machinery remain poorly understood. Because lanthanide ions closely mimic calcium, we exploited their systematically varying ionic radii to probe how calcium perturbation rewires cellular stress responses. We discovered a previously unrecognized mechanism, termed the Proteostasis Restoration Response (PRR), whereby healthy lung cells shut down the entire protein synthesis initiation machinery rather than merely attenuating translation through the canonical integrated stress response. In contrast, cancer cells lack this capacity and accumulate excess proteins, leading to cell death. These findings redefine our understanding of how cells regulate protein production under stress and have direct implications for lanthanide toxicology and ER stress-related diseases.

**ToC Graphics:** 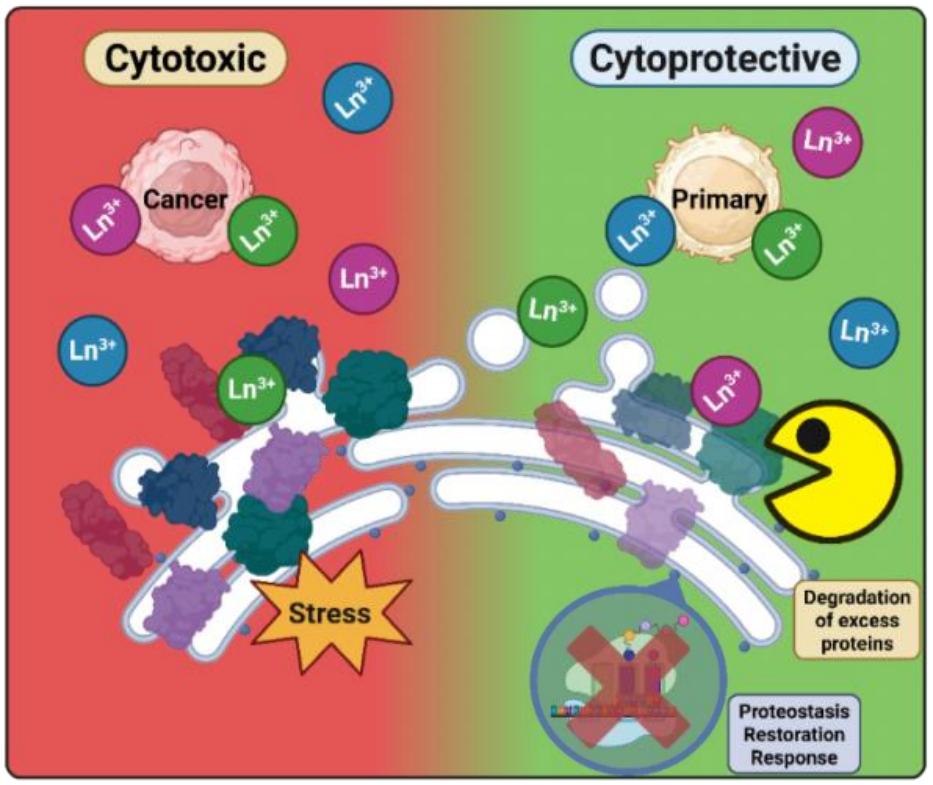

## Introduction

The US Department of Energy classifies lanthanides (Ln^3+^) as critical materials due to their essential roles across key technologies including magnetism, electronics, energy storage, catalysis, and agriculture (*1–6*). Recently, the therapeutic potential of lanthanide radioisotopes has been explored, leading to the development of ^161^Tb and ^177^Lu to treat cancer, which are either in clinical trials or on the market as Lutathera® and Pluvicto® (*7–9*). Furthermore, the development of novel compositions of stable La_2_(CO_3_)_3_ such as Fosrenol® and oxylanthanum carbonate (OLC) has alleviated patients with renal failure of hyperphosphatemia (*10–12*). Gd^3+^-based contrast agents (GBCAs) are widely used in MRI as various chemical compositions marketed as Gadovist®, Dotarem®, Clariscan®, ProHance®, MultiHance®, Eovist®, Magnevist®, Omniscan®, and OptiMARK® (*13*). Recent studies have also demonstrated that Ln^3+^ possess a unique ability in mimicking endogenous Ca^2+^ by substituting it to conduct various physiological functions in microorganisms that canonically require Ca^2+^ (*14–16*). This discovery has led to a myriad of protein engineering and genetic modification of prokaryotic microorganisms to understand Ln^3+^ uptake, separation, and biochemistry (*17–22*).

The field of Ln^3+^ biology has been investigated previously in yeasts as a eukaryotic model via genomics to reveal that Ln^3+^ strongly affect Ca^2+^ homeostasis, protein transport and localization (*15*, *23*, *24*). These promising results encouraged us to investigate Ln^3+^ modulation of Ca^2+^ and protein homeostasis in mammalian cell types to reveal a direct understanding of human biology towards Ln^3+^ exposure to complement the growing interest in theranostic Ln^3+^.

Ca^2+^ is one of the most ubiquitous endogenous metal ions in biology, having significant importance as a signaling element for the determination of a plethora of physiological functionalities. Ca^2+^ can modulate both the structural integrity and enzymatic activity of numerous proteins essential for normal physiology. Dysregulated Ca^2+^ homeostasis, whether by direct metal trafficking or secondary pathways, is implicated in many pathologies including neurodegeneration, cardiovascular disease, and cancer (*25–29*). Recent research also suggests that ER stress (ERS) associated with dysfunctional unfolded protein response (UPR) is an underlying cause for these diseases (*30–33*). ERS is defined as the accumulation of unfolded/misfolded proteins in the ER lumen, which activates the UPR as a quality control mechanism to restore proteostasis. The performance of the UPR heavily relies on Ca^2+^ homeostasis to promote protein folding, since multiple chaperone proteins, such as GRP78, GRP94, protein disulfide isomerase (PDI), calreticulin, and calnexin, bind to Ca^2+^ (*34*).

The proteostasis field has expanded significantly through extensive research on chaperones and chaperoning proteins that enhance cellular folding capacity. Central to this network is the integrated stress response (ISR), which tunes protein synthesis via simultaneous activation of eIF2α (initiating protein synthesis) and its phosphorylated form p-eIF2α (attenuating protein synthesis), alongside degradation pathways such as autophagy and the ubiquitin proteasome system (*35–49*). Nevertheless, there are still many unanswered questions, especially in the subfield of UPR in mammalian systems, which is either not well understood or misinterpreted to be a conserved mechanism of restoring proteostasis. For instance, our current understanding of the calcium-UPR nexus is limited due to the approach of investigation, which relies on the use of thapsigargin, a well-known SERCA pump inhibitor, or silencing genes associated with Ca^2+^ homeostasis to limit the influx of Ca^2+^, disrupt Ca^2+^ homeostasis, and trigger ERS (*50–54*). This approach obscures the kinetics of Ca^2+^ transport and its causal role in UPR-mediated proteostasis restoration. Another unresolved aspect of the UPR is the crosstalk of the different arms of the cascade and the temporal dynamics of the feedback mechanism in regulating proteostasis.

In this study, we employed La^3+^, Eu^3+^, and Lu^3+^ representing the early, middle, and late Ln^3+^, respectively, with progressively decreased similarity to Ca^2+^ in terms of ionic radii to model different levels of Ca^2+^ surge-purge dynamics. We first identified the inhibitory concentrations (IC_50_ and IC_20_) of these Ln^3+^ in two cell lines: A549 and HSAEC (Fig. S1). We chose these cell lines to not only compare the UPR of diseased and healthy lung cell types, respectively, but to also extend beyond traditional models of hyper/hypocalcemia, which have largely been restricted to cardiac, neuronal, and skeletal systems (*55–57*). Subsequently, we screened the UPR cascade across multiple durations of exposure as well as recovery to characterize the temporal dynamics of UPR signaling and the crosstalk among the compartments in reviving proteostasis. This approach allowed us to explore an unidentified mechanism of protein translation regulation, observed in HSAEC cells, which shuts down eIF2α expression in response to the inhibition of p-eIF2α to prevent nascent protein synthesis, which we refer to as the proteostasis restoration response (PRR). PRR proved more effective at restricting protein synthesis than ISR. We have identified that this feature was contingent on the cells’ innate ability to process acute hypercalcemia from the surge of Ca^2+^ ions, attributed to Ln^3+^ uptake through Ca^2+^ mimicry, functioning as a pro-survival mechanism leading to apoptotic avoidance. Because cancer cells exhibit intrinsically downregulated Ca^2+^ homeostasis (*27*), a robust purge of Ca^2+^ ions was observed in response to Ln^3+^ uptake, leading to hypocalcemia. This depletion of Ca^2+^ ions led to inefficient ISR and reduced ER-associated degradation (ERAD) capacities leading to apoptosis. Further examination at different time points of exposure (3, 6, 12, and 24 h) and recovery (24, 48, 72, and 96 h) consolidated the temporal dynamics of Ln^3+^-induced Ca^2+^ perturbation in regulating different compartments of the UPR. We identified that the intermediary feedback loop between p-eIF2α and XBP1 splicing regulates PRR activation, while ATF6 cleavage and XBP1 splicing promoted ERAD. Moreover, we confirmed that PRR activation is temporally controlled as an immediate response to ERS, which subsequently transitions to ISR during recovery time points to continue proteostasis facilitation.

This study aims to achieve a direct understanding of Ln^3+^ in cancer and healthy mammalian contexts, bridge gaps in our understanding of the calcium-UPR nexus, as well as reveal a new mechanism of protein synthesis regulation.

## Results

### ERS sensor responses to Ln^3+^ exposure are not conserved across cell types

To investigate ERS, we analyzed the expression profiles associated with its early signaling responses: phosphorylation of PERK and IRE1α in A549 and HSAEC cells exposed for 24 h to Ln^3+^ (Fig. 1) (*58*). In A549 cells, Ln^3+^ exposure induced the phosphorylation of PERK (p-PERK) (Fig. 1A). In contrast, HSAEC cells exhibited sustained PERK expression under most exposure conditions, except La^3+^ at IC_50_ and Lu^3+^ at IC_20_, where it was downregulated. PERK phosphorylation was suppressed to varying degrees across all Ln^3+^ exposure conditions in HSAEC cells. To quantify the magnitude of ERS following Ln^3+^ exposure, we evaluated PERK activation by determining the ratio of phosphorylated PERK to total PERK protein expression (p-PERK/PERK) (Fig. 1B) (*59–62*). A549 cells had a higher p-PERK/PERK ratio compared to HSAEC cells, indicating sustained ERS in response to Ln^3+^ exposure (Table S1).

**Fig. 1.**
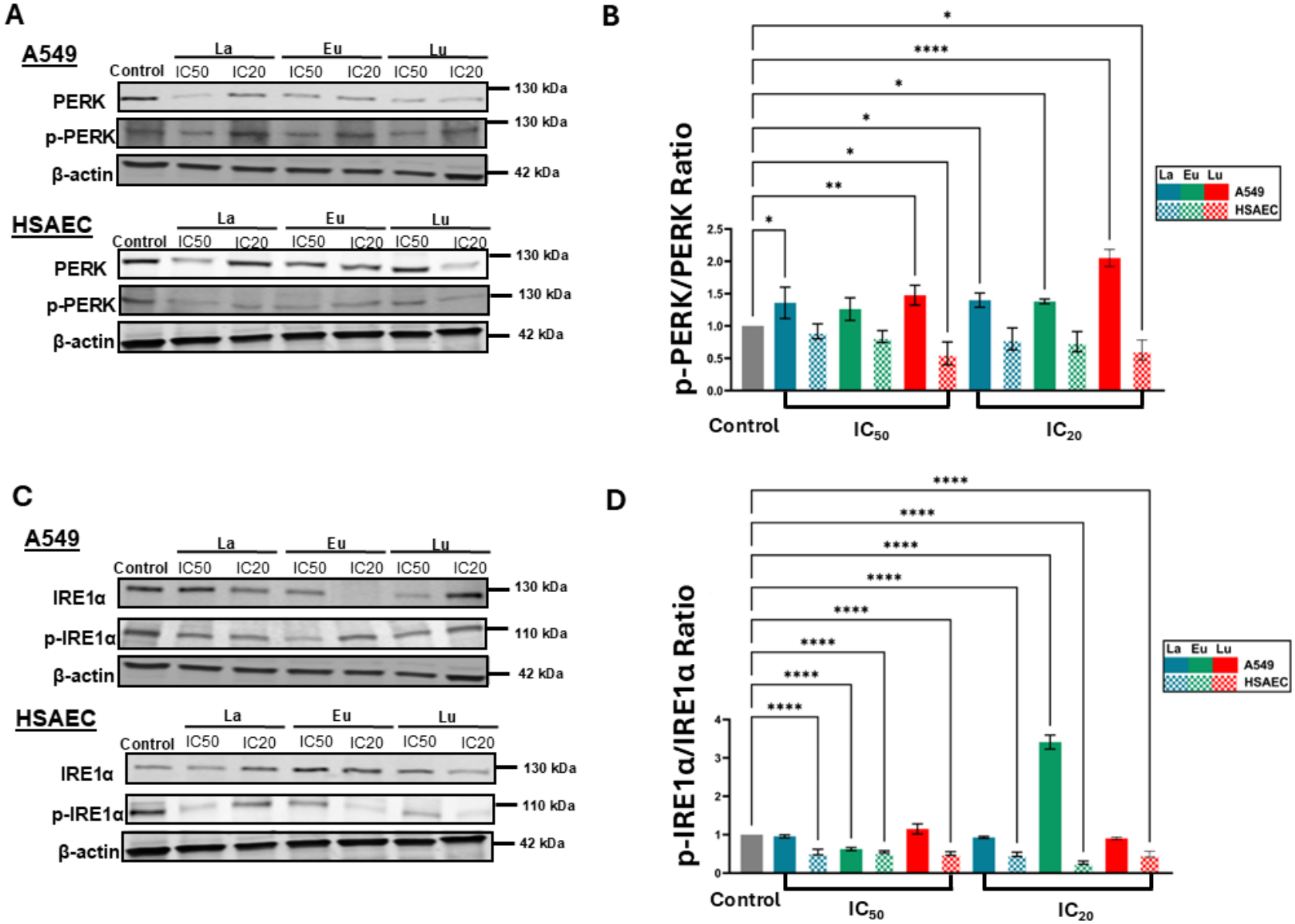
Investigating Ln^3+-^induced ERS. **(A)** Western blot analysis of PERK, p-PERK post Ln^3+^ exposure in A549 and HSAEC cells. (**B)** p-PERK to PERK ratio is used to determine Ln^3+^-induced ERS from p-PERK activation (normalized to β-actin). **(C)** Western blot representation of IRE1α and p-IRE1α (normalized to β-actin) of A549 and HSAEC cells exposed to Ln^3+^ at IC_50_ and IC_20_. (**D)** Protein expressions were quantified to calculate for p-IRE1α ratio (normalized to β-actin) to determine phosphorylation levels attributed to ERS. Data are presented as mean ± SD. A one-way ANOVA with Dunnett’s test was employed to compare exposure conditions to control where * = p ≤ 0.05, ** = p ≤ 0.01, and **** = p ≤ 0.0001 (n=3).

The next arm of the UPR cascade involves IRE1α, which can initiate ERAD and/or RIDD. The former degrades proteins, while the latter shuts down protein translation by degrading ER-associated mRNAs, leading to apoptosis (*63–65*). In A549 cells, exposure to La^3+^ at IC_20_, Eu^3+^ at both doses, and Lu^3+^ at IC_50_ demonstrated a reduction or inhibition of IRE1α while phosphorylation of IRE1α (p-IRE1α) was sustained for all exposure conditions except Eu^3+^ IC_50_ (Fig. 1C). In HSAEC cells, IRE1α expression remained at baseline levels for La^3+^ IC_50_ and Lu^3+^ IC_20_ but was upregulated for La^3+^ at IC_20_, both doses of Eu^3+^, and Lu^3+^ at IC_50_. p-IRE1α levels were reduced upon Ln^3+^ exposure in varied proportions (Fig. 1C). Quantification of the p-IRE1α to IRE1α ratio allowed comparison of phosphorylation dynamics between the two cell lines (Fig. 1D). As a result of Ln^3+^ exposure, IRE1α was phosphorylated in A549 cells (Table S2).

### Role of ERS in determining cell fate

To determine whether 24 h exposure to Ln^3+^ promotes cytotoxic or cytoprotective effects, we investigated CHOP and GRP78 protein expression profiles. CHOP is a transcription factor triggering apoptotic pathways in the nucleus via the PERK cascade (*66*, *67*). When the ER detects the occurrence of ERS from the phosphorylation events of PERK and IRE1α, it promotes cell survival by upregulating the chaperone protein GRP78 to fold unfolded/misfolded proteins (*68*). Western blot analysis revealed that GRP78 remained at basal expression levels in both A549 and HSAEC cell lines following Ln^3+^ exposure (Fig. 2A), suggesting that ER plasticity enables UPR regulation while preserving protein-folding capacity. This was also confirmed upon quantifying the protein expression bands (Fig. 2B).

**Fig. 2.**
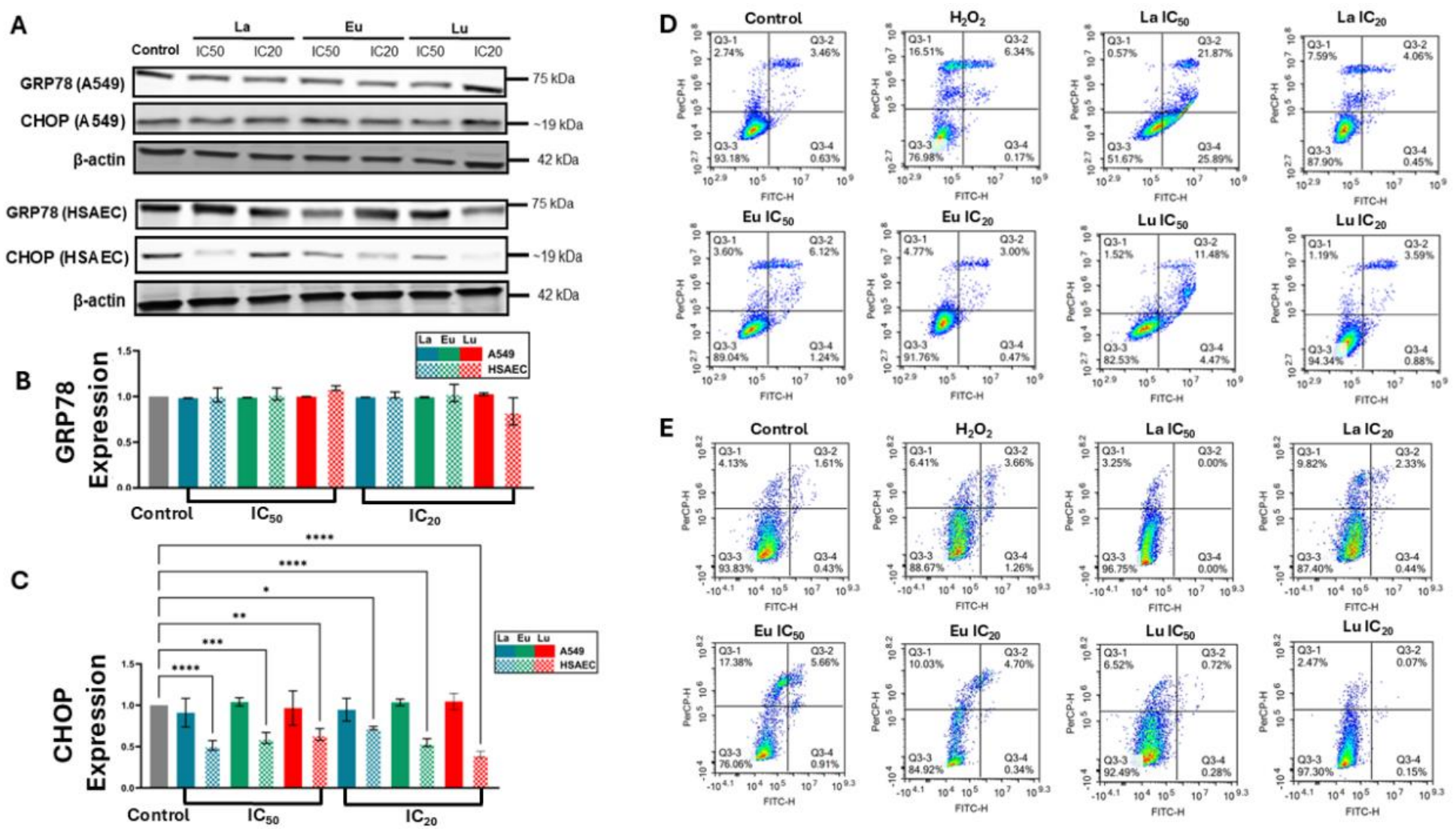
Role of UPR in determining cell fate and ER plasticity. **(A)** Western blot comparison of GRP78 and CHOP between A549 and HSAEC post Ln^3+^ exposure. **(B)** Quantification of GRP78 protein expressions normalized to β-actin. **(C)** Relative CHOP expression was quantified and normalized to β-actin. Data are presented as mean ± SD. A one-way ANOVA with Dunnett’s test was employed to compare exposure conditions to control where * = p ≤ 0.05, ** = p ≤ 0.01, *** = p ≤ 0.001, and **** = p ≤ 0.0001 (n=3). (**D)** Annexin V/PI apoptosis assay performed using Flow Cytometry on A549 cells treated with Ln^3+^ (n = 3). **(E)** Flow Cytometry apoptosis assay conducted on HSAEC cells exposed to Ln^3+^ (n = 3). H_2_O_2_ was used as a positive control for cell death. Q3-3 – Live cells, Q3-1 – Necrosis, Q3-4 – Early apoptosis, Q3-2 – Late apoptosis.

CHOP expression also remained at basal levels in A549 cells exposed to Ln^3+^ relative to control (Fig. 2A). However, Annexin V/PI apoptosis assays revealed that Ln^3+^ IC_50_ exposures induced apoptosis, whereas IC_20_ concentrations of La^3+^ and Eu^3+^ primarily caused necrosis, and Lu^3+^ at IC_20_ did not induce significant cell death (Fig. 2D). HSAEC cells exhibited an overall suppression of CHOP expression following Ln^3+^ exposure, with significant inhibition observed for La^3+^ at IC_50_ and Lu^3+^ at IC_20_ (Fig. 2A). To confirm this feature, we analyzed apoptosis and necrosis by flow cytometry, revealing trends consistent with the western blot results (Fig. 2E). Specifically, La^3+^ IC_50_ and Lu^3+^ IC_20_ induced neither apoptosis nor appreciable necrosis, while La^3+^ at IC_20_ and Eu^3+^ at both concentrations resulted in necrotic features. Lu^3+^ IC_50_ also produced necrotic attributes with minimal apoptosis. The presence of necrosis under certain exposure conditions could be indicative of acute ERS, suggesting that Ln^3+^ exposure leads to adaptive cytoprotective mechanisms in HSAEC cells, while triggering maladaptive cytotoxicity in A549 cells (Fig. 2C). Quantification of flow cytometry data has been represented in Fig. S2, which depicts the sum of early and late apoptosis.

### Ln^3+^-altered regulation of protein translation

We further investigated the central machinery in regulating protein translation by analyzing the expressions of eIF2α, which initiates protein translation, and its phosphorylated form, p-eIF2α, which attenuates translation (Figs. 3A and 3D) (*69*). Previous studies established that the concurrent activation of eIF2α and p-eIF2α, referred to as the integrated stress response (ISR), limits global protein translation (*44*), while the failure to phosphorylate eIF2α causes unrestricted protein production, a hallmark of ERS (*66*). In A549 cells, most 24 h of Ln^3+^ exposure did not alter total eIF2α expression but either suppressed (La^3+^ at both IC values, Lu^3+^ IC_20_) or inhibited (Eu^3+^ at both IC values, Lu^3+^ IC_50_) its phosphorylation (Fig. 3A). In HSAEC cells, a similar inhibition of phosphorylation was observed following 24 h exposure of La^3+^ (both IC values), Eu^3+^ (IC_50_), and Lu^3+^ (IC_20_), accompanied by eIF2α suppression, identified to be the proteostasis restoration response (PRR) (Fig. 3B). La^3+^ at IC_50_ and Lu^3+^ at IC_20_ also demonstrated the suppression of the PERK-eIF2α-ATF4-CHOP axis, which was attributed to the apoptotic avoidance response observed in HSAEC cells (Figs. 1A, 2A, 3B, and S3). Moreover, we observed that eIF2α regulated ATF4 expression irrespective of p-eIF2α status (Fig. S3). Notably, Eu^3+^ IC_20_ and Lu^3+^ IC_50_ increased eIF2α expression, which was complemented by enhanced phosphorylation. To quantify these effects, we plotted the ratio of p-eIF2α to eIF2α as an indicator of translation control (*70*), where a lower ratio corresponds to increased protein translation and potential ERS due to the accumulation of excess proteins (Fig. S4).

**Fig. 3.**
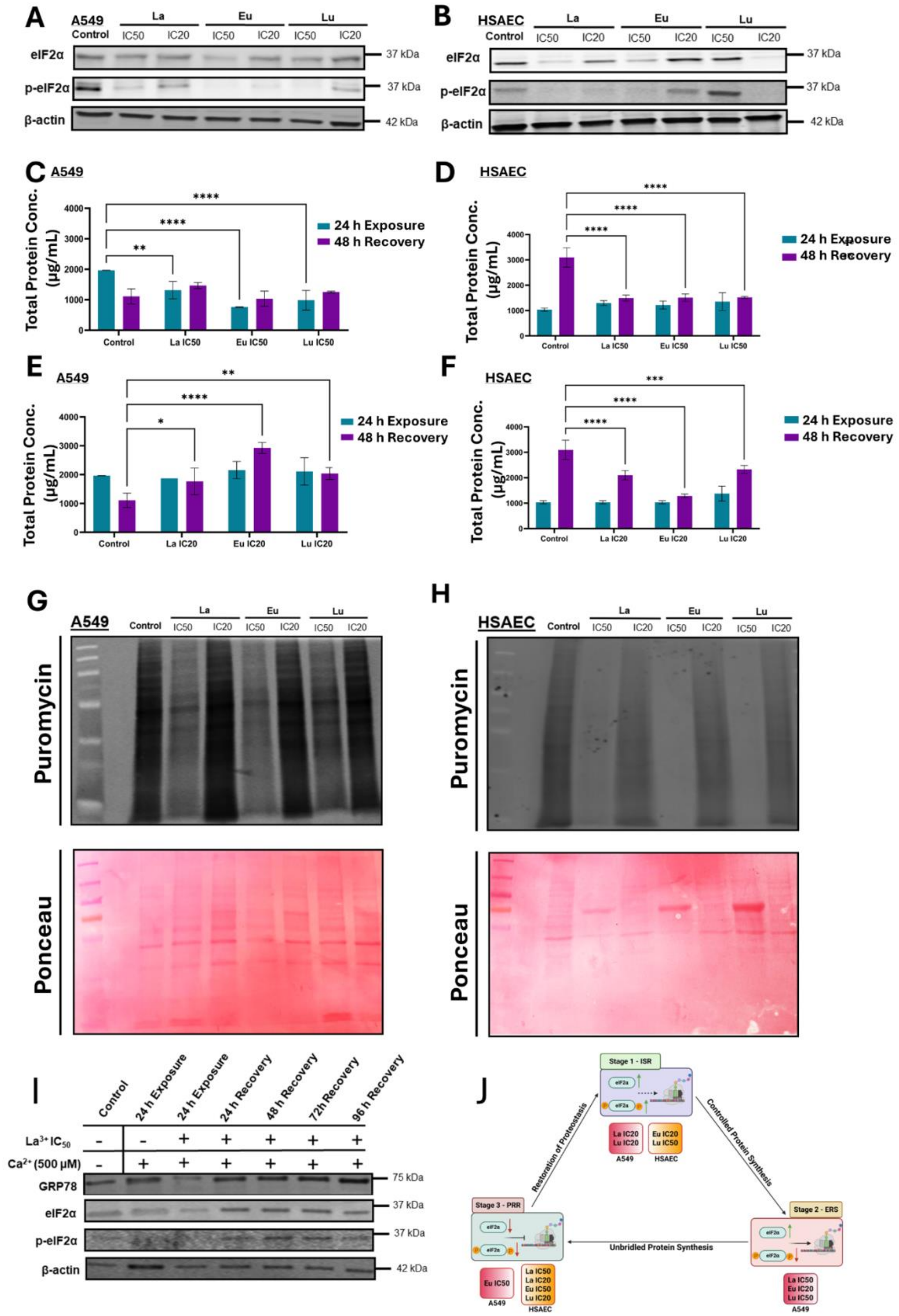
Protein synthesis regulation influenced by Ln^3+^ exposure. **(A**) Western blot analysis of eIF2α and p-eIF2α expressions (normalized to β-actin) in A549. (**B**) Western blot analysis of eIF2α and p-eIF2α expressions (normalized to β-actin) in HSAEC. **(C)** Total protein quantified using BCA Assay of A549 cells treated with Ln^3+^ at IC_50_ 24h exposure and at 48h recovery stage. **(D**) Total protein quantified using BCA Assay of HSAEC cells treated with Ln^3+^ at IC_50_ 24h exposure and at 48h recovery stage. (**E**) Total protein quantified using BCA Assay of A549 cells treated with Ln^3+^ at IC_20_ 24h exposure and at 48h recovery stage. **(F)** Total protein quantified using BCA Assay of HSAEC cells treated with Ln^3+^ at IC_20_ 24h exposure and at 48h recovery stage. Data are presented as mean ± SD. A one-way ANOVA with Dunnett’s test was employed to compare exposure conditions to control where * = p ≤ 0.05, ** = p ≤ 0.01, *** = p ≤ 0.001, **** = p ≤ 0.0001 (n = 3). (**G**) Nascent protein synthesis levels in A549 cells exposed to Ln^3+^ measured using SUnSET assay along with Ponceau stain images to represent protein loading. **(H)** Nascent protein synthesis levels in HSAEC cells exposed to Ln^3+^ measured using SUnSET assay along with Ponceau stain images to represent protein loading. **(I)** Western blots representing the proteostasis revival via temporal transition from PRR stage to ISR stage examining protein folding (GRP78) and translational (eIF2α and p-eIF2α) capacities of HSAEC cells exposed to La^3+^ at IC_50_ with and without the supplementation of 500 µM Ca^2+^. **(J**) Schematic illustration of the activation and/or suppression of eIF2α and p-eIF2α post Ln^3+^ exposure in A549 (red boxes) and HSAEC (yellow boxes) to depict the three stages of protein synthesis regulation.

To investigate this feature at the phenotypic level, we conducted BCA protein quantification assays on cells exposed to Ln^3+^ for 24 h exposure and at 48 h recovery time points, respectively, to represent protein synthesis levels (Figs. 3C-F). Control A549 cells displayed lower protein translation with time, possibly as an intrinsic survival mechanism specific to cancer cells to sustain their highly proliferative nature, while control HSAEC cells underwent increased protein translation with time, consistent with the lower p-eIF2α expression observed in these cells compared to A549 (Figs. 3A-F). In A549 cells, we noted an increase in total protein concentrations after 48 h of recovery when the cells were exposed to Ln^3+^ at IC_50_ and Eu^3+^ IC_20_ for 24 h (Figs. 3C and 3E), consistent with the reduction in protein translation ratio (Fig. S4). In contrast, La^3+^ and Lu^3+^ at IC_20_ did not significantly alter the protein translation ratio, which was reflected in the total protein content at 48 h (Figs. 3C and 3E). In HSAEC cells, Ln^3+^ exposure led to reduced total protein concentration at the 48-h recovery time point, which may be attributed to either (i) suppression or inhibition of both eIF2α and p-eIF2α via PRR, or (ii) activation of eIF2α and p-eIF2α which also facilitates proteostasis (Figs. 3D and 3F).

We further examined nascent protein translation using SUrface SEnsing of Translation (SUnSET) assay, which uses puromycin that mimics tRNA and labels proteins by getting incorporated into nascent protein chains (*71*). A549 cells exposed to Ln^3+^ at IC_50_ for 24h demonstrated a reduction in nascent protein synthesis, while at IC_20_ there wasn’t any reduction (Fig. 3G). This was corroborated by the results obtained from the BCA assay at a similar time point. However, HSAEC cells showed significant diminution of protein translation at IC_50_ and reduced protein synthesis at IC_20_ relative to control HSAEC cells and compared to A549 cells exposed to Ln^3+^ at IC_50_ (Fig. 3H). This is attributed to the activation of PRR as well as strong ISR induction by Ln^3+^ in HSAEC cells, which was not as robust in A549 cells.

Subsequently, we investigated the temporal regulation of the newly observed PRR in HSAEC cells by exposing them to La^3+^ IC_50_ supplemented with 500 µM Ca^2+^ for 24h (Fig. 3I). Ca^2+^ supplementation was performed to differentiate whether this attribute was associated with the deplete or replete of Ca^2+^ via La^3+^ exposure, since La^3+^ is the most comparable to Ca^2+^ based on ionic radius. First, we observed exposure to Ca^2+^ alone led to the inhibition of p-eIF2α, similar to single exposure to La^3+^ at IC_50_ as well as combined exposure to La^3+^ at IC_50_ supplemented with 500 µM Ca^2+^. Second, we observed that eIF2α was not inhibited with single exposure to Ca^2+^, but was suppressed under the combined La^3+^ + Ca^2+^ exposure, similar to single exposure to La^3+^ at IC_50_. This suggests that La^3+^ physiologically mimics Ca^2+^ and at IC_50_ regulates the surge of Ca^2+^ with or without the supplementation of Ca^2+^ to promote PRR. Furthermore, we also observed PRR in A549 cells under co-exposure of La^3+^ at IC_50_ with Ca^2+^ as well as both doses of Eu^3+^ and Lu^3+^ with Ca^2+^ supplementation (Fig. S6).

Finally, we observe PRR to be an immediate response of cells to the perturbation of Ca^2+^ homeostasis via Ln^3+^ exposure. Starting at a 24h recovery time point (in the absence of IC_50_ La^3+^ + 500 µM Ca^2+^ and when cells were supplemented with normal media) HSAEC cells activated ISR to further facilitate proteostasis, which continued for 96 h until they restored protein synthesis levels comparable to control (Figs. 3I and S5). Figure 3J schematically represents the temporal dynamics of protein synthesis regulation: Stage 1 is ISR and corresponds to the activation of both eIF2α and p-eIF2α; Stage 2 is ERS and corresponds to the activation of eIF2α alone; and Stage 3 is PRR that corresponds to the suppression or inhibition of both eIF2α and p-eIF2α.

Moreover, the replete of Ca^2+^ via La^3+^ exposure at IC_50_ was evidenced by the suppression of GRP78 when HSAEC cells were exposed to La^3+^ at IC_50_ + 500 µM Ca^2+^ for 24h. Interestingly, this feature was also observed when A549 cells were exposed to various Ln^3+^ + 500 µM Ca^2+^ (Fig. S6). Both doses of Eu^3+^ as well as Lu^3+^ and La^3+^ at IC_50_ under combined exposure with 500 µM Ca^2+^ in A549 cells caused the suppression of GRP78, whereas La^3+^ at IC_20_ demonstrated basal expression levels. Fricker previously suggested that the inhibitory or stimulatory effects of Ln^3+^ ions depend on the native enzymatic functions of Ca^2+^ (*10*). Consistent with this concept, we propose that the similarity of Ln^3+^ to Ca^2+^ may either potentiate or counteract calcium’s physiological function, explaining why Eu^3+^ and Lu^3+^ independent of the dose led to the suppression of GRP78, which indicates GRP78 can serve as a recognition element to discern Ln^3+^ in its similarity to Ca^2+^.

### Ln^3+^-induced perturbation of Ca^2+^ homeostasis is cell-type specific

We further investigated cell-type-specific Ca²⁺ homeostasis and the dynamics of its perturbation following 24 h exposure to Ln^3+^ to elucidate the distinct biological responses elicited by different Ln³⁺ stimuli. We first profiled SERCA2 ATPase, which is responsible for pumping Ca^2+^ from the cytosol into the ER lumen, and µ-Calpain, which is a sensitive Ca^2+^-binding protein that gets activated by the slightest increase in cytosolic Ca^2+^ concentrations (Fig. 4A) (*72*, *73*). Most cancer cells typically downregulate Ca^2+^ pumping (*74–76*), which further led to the decline in SERCA2 ATPase expression under most conditions (La^3+^ IC_20_/IC_50_, Eu^3+^ IC_20_/IC_50_, and Lu^3+^ IC_50_). This is attributed to the functional exhaustion of SERCA2 ATPase as a result of the massive surge in Ca^2+^ by Ln^3+^. In contrast, we noted a slight downregulation of µ-calpain with La^3+^ but an enhancement with Eu^3+^ and Lu^3+^ exposures. This feature can also be observed under combined Ln^3+^ + Ca^2+^ exposure in A549 cells, which demonstrated SERCA2 ATPase to be suppressed for most combined exposures with this phenomenon being most pronounced for La^3+^ at IC_50_ and Lu^3+^ at IC_50_ with the supplementation of Ca^2+^ (Fig. S6). This was followed by an increase in µ-Calpain for all exposure conditions except La^3+^ at IC_20_ supplemented with Ca^2+^. Taken together, these findings demonstrate that La^3+^ exhibits the strongest mimicry of Ca^2+^. Specifically, La^3+^ exposure at IC_50_ triggers a robust Ca^2+^ surge followed by a subsequent purge, an effect absent at the IC_20_. In contrast, Eu^3+^ and Lu^3+^ induce Ca^2+^ purging at both concentrations, a mechanism corroborated by elevated µ-Calpain expression, while Ca^2+^ supplementation restores the ER lumen’s Ca^2+^ reserve. Likewise, the inhibition of GRP78 in A549 cells under combined exposure of Ln^3+^ + 500 µM Ca^2+^ (Fig. S6) could be explained from this modulation of Ca^2+^ homeostasis. GRP78 is a low-affinity Ca^2+^-binding chaperone protein (*77–80*), whose activity is contingent on ER lumen’s Ca^2+^ reserve such that it is inactivated as a result of sufficient Ca^2+^ reserve. When GRP78 is inactive it is bound to the three ER sensor proteins: PERK, IRE1α, and ATF6α, preventing their phosphorylation and cleavage activities (*81*). We confirmed that this was via the disruption of Ca^2+^ homeostasis and not perturbation of Mg^2+^ levels by Ln^3+^ from ATF6α expressions (Fig. S7). We demonstrated that 24 h combined exposure of Ln^3+^ with 500 µM Mg^2+^ did not stop ATF6 cleavage whereas combined exposure with 500 µM Ca^2+^ inhibited ATF6 cleavage at all doses of Ln^3+^. ICP-OES elemental analysis following 24 h exposure at IC_50_ corroborated this distinct regulation: A549 cells suffered a severe collapse in intracellular Ca^2+^ under Eu^3+^ and Lu^3+^ with modest lanthanide uptake, whereas HSAEC cells maintained elevated Ca^2+^ across all treatments alongside a progressive increase in lanthanide uptake (Figs. 4B and 4D). We propose that this Ca^2+^ retention dictates divergent cellular fates through GRP78 gating; Ca^2+^ depletion from the ER lumen in A549 cells promotes GRP78 dissociation to trigger a cytotoxic UPR cascade, whereas elevated Ca^2+^ in HSAEC avoids GRP78 activation, preserving proteostasis and favoring a cytoprotective response.

**Fig. 4.**
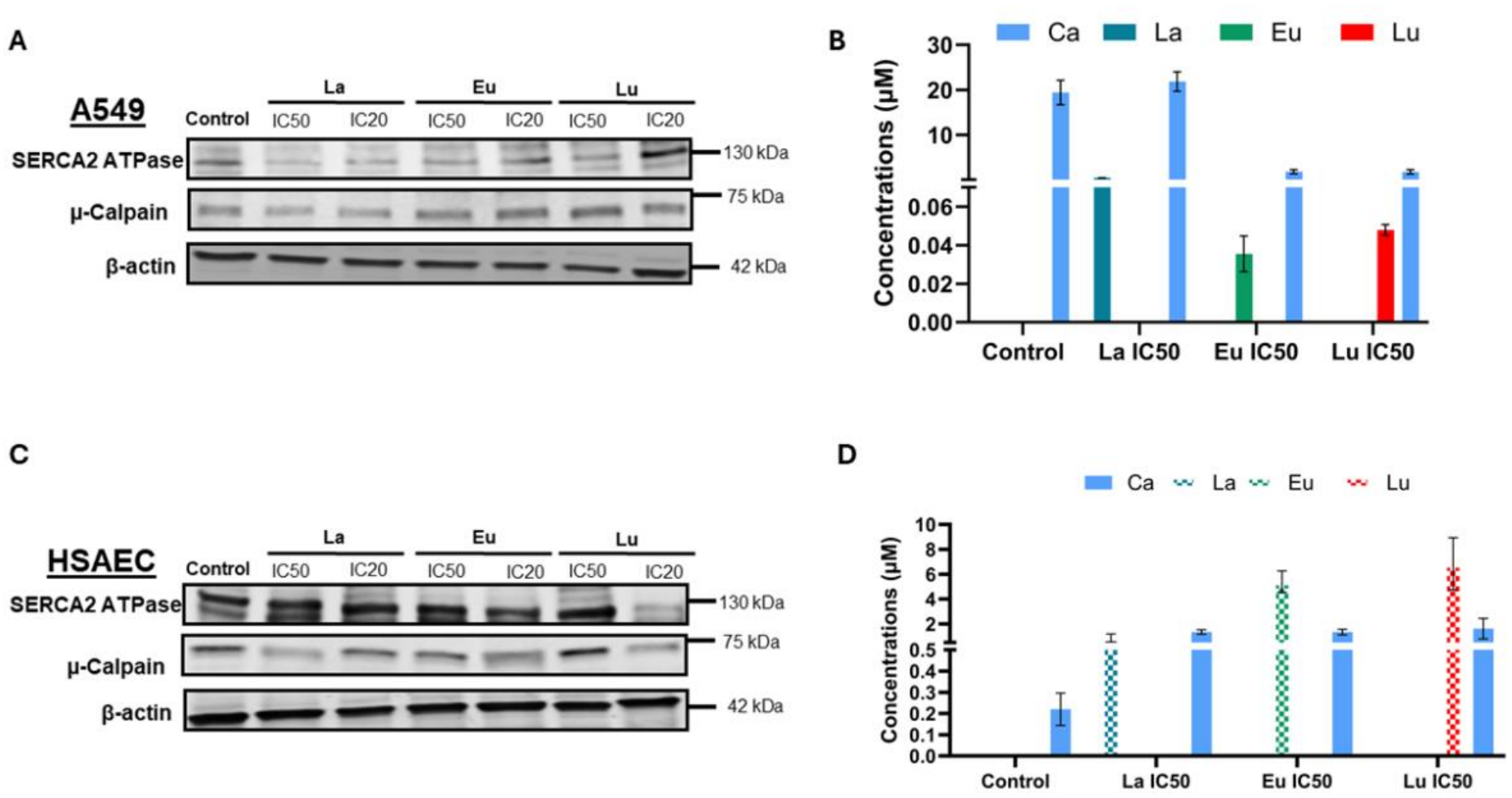
Disruption of Ca^2+^ homeostasis by Ln^3+^ is cell-type specific. **(A)** Western blots of SERCA2 ATPase and µ-Calpain (normalized to β-actin) post 24 h Ln^3+^ exposure in A549 cell line. (**B)** ICP-OES measurements of intracellular Ca^2+^ concentrations of control A549 cells and A549 cells exposed to Ln^3+^ at IC_50_ (n ≥ 8). **(C)** Western blots of SERCA2 ATPase and µ-calpain (normalized to β-actin) post 24 h Ln^3+^ exposure in HSAEC cell line. **(D)** ICP-OES measurements of intracellular Ca^2+^ concentrations of control HSAEC cells and HSAEC cells exposed to Ln^3+^ at IC_50_ (n ≥ 4).

In HSAEC cells, most exposure conditions induced an upregulation of SERCA2 ATPase, except for Lu^3+^ IC_20_, accompanied by a downregulation of µ-Calpain (Fig. 4C). To further examine the disruption of calcium homeostasis, we examined the Ca^2+^ ratio, which is the ratio of SERCA2 ATPase to µ-Calpain expression (Fig. S8). This ratio serves as an indicator of calcium flux efficiency, where higher values suggest effective Ca^2+^ flux, and lower values correspond to impaired transport. HSAEC cells had a higher ratio than A549 cells upon Ln^3+^ exposure (Table S3). This suggests that Ln^3+^ are able to remodel the UPR by altering Ca^2+^ homeostasis.

### ATF6*α* cleavage-XBP1 splicing signaling axis activates ERAD

The final arm of the UPR cascade involves ATF6α, which translocates to the Golgi apparatus for proteolytic cleavage. This cleavage produces the p50 domain that communicates with the nucleus to promote ERAD, which facilitates the degradation of excess proteins in cooperation with XBP1 splicing (XBP1 (s)) (*82*, *83*). In A549 cells exposed to Ln^3+^ for 24 h, both cleaved and uncleaved forms of ATF6α were suppressed under IC_50_ conditions, while IC_20_ exposures produced minimal effects. Most Ln^3+^ exposure conditions at 24 h in HSAEC cells maintained a homeostatic cleavage pattern similar to that observed for A549 cells at IC_20_, except for La^3+^ IC_50_, which caused a reduction in both forms, and Lu^3+^ IC_20_, which preserved the full ATF6α (p90) (Fig. 5A). This feature was also observed when HSAEC cells were exposed to Ln^3+^ + Ca^2+^, which suggests the replenishment of Ca^2+^ leads to the inactivation of ATF6α, thereby preserving p90 (Fig. S7). Quantification of cleaved ATF6α expression (Fig. 5B) revealed similar levels of expression for La^3+^ at both doses in both cell types. Conversely, exposure to Eu^3+^ IC_50_ led to higher expression in HSAEC than in A549 cells, while Eu^3+^ IC_20_ resulted in similar expression levels for both cell lines. Exposure to Lu^3+^ IC_50_ yielded the same effect as Eu^3+^ IC_50_, whereas effects of Lu^3+^ IC_20_ had lower expression levels for HSAEC compared to A549 (Table S4).

**Fig. 5.**
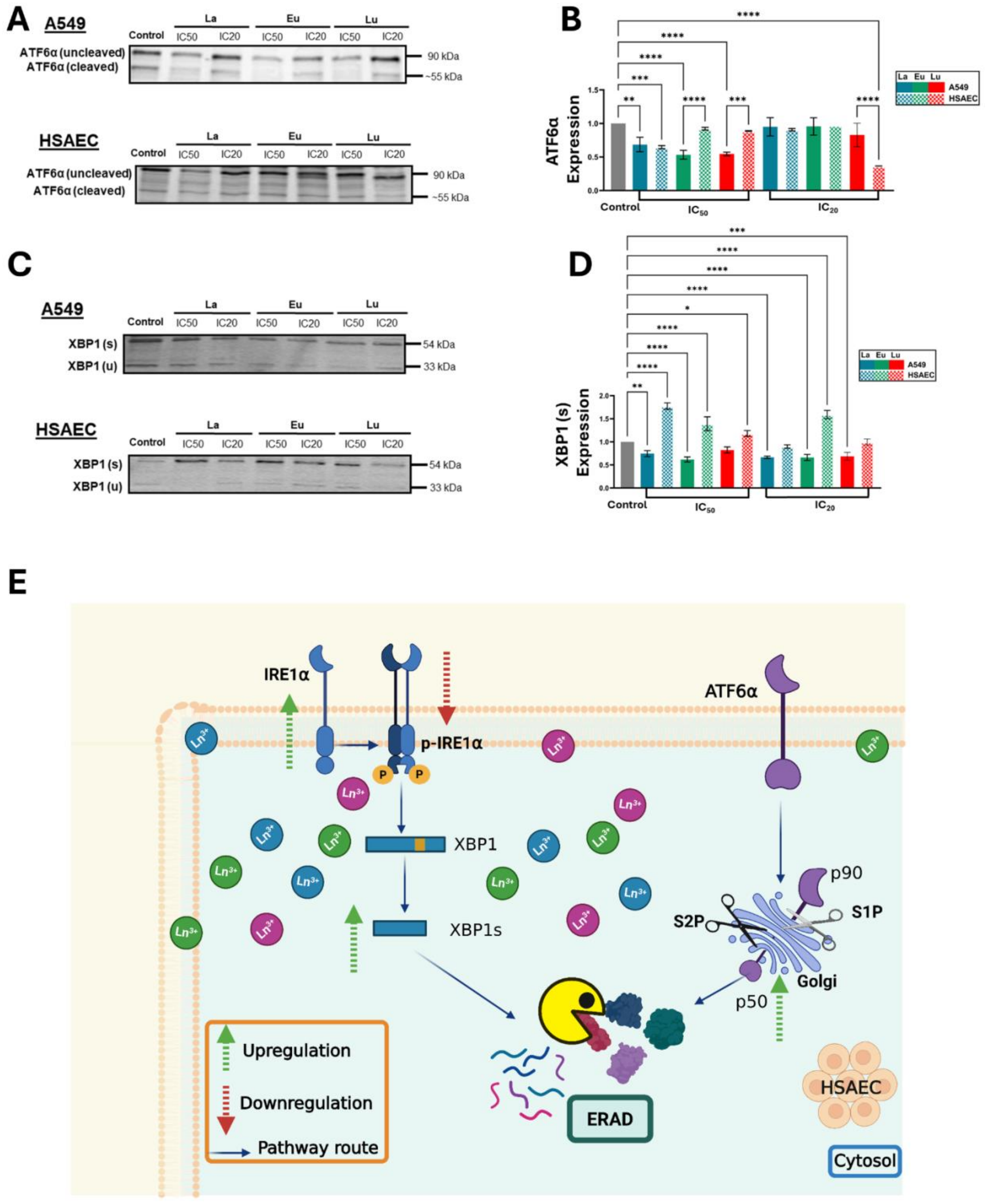
Activation of ERAD to counter Ln^3+^-induced ERS. **(A)** Western blot images of ATF6α (cleaved and uncleaved) in A549 and HSAEC cells exposed to Ln^3+^ exposures. (**B)** Quantification of ATF6α (cleaved) expression, normalized to β-actin. Data are presented as mean ± SD. A one-way ANOVA with Dunnett’s test was employed to compare exposure conditions to control where ** = p ≤ 0.01, *** = p ≤ 0.001, **** = p ≤ 0.0001 (n=3). **(C)** Western blot analysis of XBP1 (unspliced and spliced – XBP1 (u) and XBP1 (s), respectively). **(D)** XBP1 (u) expressions were quantified and normalized to β-actin. Data are presented as mean ± SD. A one-way ANOVA with Dunnett’s test was employed to compare exposure conditions to control where * = p ≤ 0.05, ** = p ≤ 0.01, *** = p ≤ 0.001, **** = p ≤ 0.0001 (n=3). **(E)** Schematic representation of the ERAD mechanism employed by HSAEC when reacting to Ln^3+^ exposure.

Downregulation of the IRE1α–p-IRE1α axis promotes the splicing of XBP1 (XBP1 (s)) (*84*), which is subsequently responsible for the activation of ERAD in conjunction with ATF6α. Given their cancerous biology, A549 cells exhibit a higher basal expression of XBP1 (s) to alleviate ERS associated with increased proliferation, compared to HSAEC cells (*85*). Ln^3+^ exposure suppressed the unspliced version of XBP1 (XBP1 (u)) and also reduced XBP1 (s) expression in A549 cells, thus activating RIDD to induce apoptosis as seen from CHOP expression and flow cytometry investigations (*86*). XBP1 (s) was significantly upregulated and XBP1 (u) was completely inhibited for most metal exposures in HSAEC cells exposed to Ln^3+^ (Figs. 5C and 5D). These results suggest that activation of IRE1α along with the suppression of p-IRE1α and the expression of XBP1 (s) in conjunction with ATF6α cleavage could be responsible for ERAD in HSAEC cells.

### Temporal dynamics of PRR signaling in HSAEC cells following Ln^3+^-induced Ca^2+^ perturbation

We have been successful in delineating that different Ln^3+^ with varying similarity in ionic radii to Ca^2+^ can capture the nuances in the modulation of the UPR. As a result, we identified an unexplored non-canonical mechanism to control protein translation and restore proteostasis, termed as PRR. This mechanism was a paramount mode of cytoprotecting HSAEC cells against La^3+^ exposure at IC_50_ and Lu^3+^ at IC_20_ in causing apoptotic avoidance. Thus, we further examined the temporal dynamics of PRR activation under these two exposure regimens by progressively increasing exposure duration from 3 to 12 h (Fig. 6). Through investigating various time points, we confirmed that GRP78 has the ability to recognize lanthanides most similar, in atomic radii, to Ca^2+^. La^3+^ exposure does not inhibit GRP78 expressions, whereas Lu^3+^ exposure inhibits this expression at 6 h and returns expression at 12 h. This suggests an oscillatory effect where Lu^3+^ gets purged out and to replenish its Ca^2+^ reserve, surges Ca^2+^, thus temporarily shutting down GRP78 (Fig. 6A). However, the dynamic nature of the cell possibly uptakes Ln^3+^ again and continues to facilitate the surge-purge of Ln^3+^ and Ca^2+^.

**Fig. 6.**
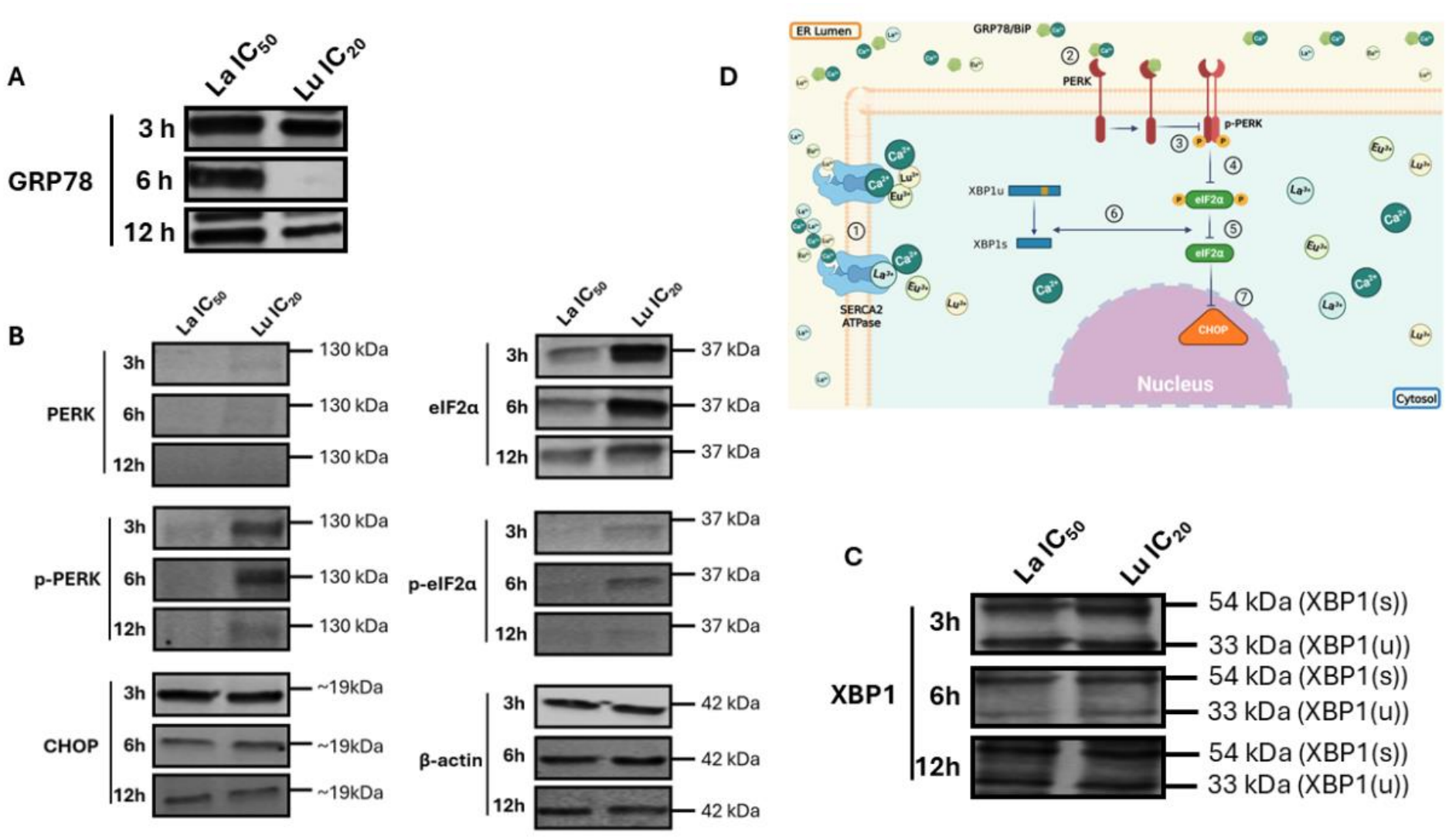
Temporal dynamics of PRR induction in HSAEC cells exposed to La^3+^ at IC_50_ and Lu^3+^ at IC_20_. **(A)** Western blots of protein expressions of GRP78 in HSAEC cells exposed to La^3+^ and Lu^3+^ at IC_50_ and IC_20_, respectively, at three time points of exposure (n = 3). (**B**) Western blots of protein expressions of PERK, p-PERK, eIF2α, p-eIF2α, and CHOP in response to La^3+^ and Lu^3+^ exposure at IC_50_ and IC_20_, respectively, at three time points of exposure (n = 3). **(C)** Western blot of the oscillating changes in XBP1 (u) and XBP1 (s) expression levels in response to La^3+^ and Lu^3+^ exposure at IC_50_ and IC_20_, respectively, at three time points of exposure (n = 3). **(D)** Schematic illustration of Ln^3+^-induced Ca^2+^ perturbation and its causal role in activating PRR.

We observe PERK expression begin to reduce for both metal exposures at 3 h. La^3+^ exposure rapidly attenuated p-PERK within 3 h whereas Lu^3+^ exposure did not inhibit p-PERK until 12 h (Fig. 6A). This further confirms that greater similarity of a Ln^3+^ to Ca^2+^ (La^3+^) facilitates a more robust signaling response than a Ln^3+^ with less similarity (Lu^3+^) whose responses are dose and duration of exposure dependent. As a result of the inhibition of PERK autophosphorylation, eIF2α is unable to undergo phosphorylation. Lu^3+^ allowed us to capture the temporal suppression of p-eIF2α from 3 to 12 h following the progressive reduction in the autophosphorylation of PERK, whereas we were unable to observe this phenomenon with La^3+^ owing to a more rapid cellular response associated with the strong Ca^2+^ surge by La^3+^. Likewise, we observe total eIF2α expression also progressively declines with time in response to the suppression of p-eIF2α. The attenuation of the PERK signaling cascade can be seen to directly restrict apoptosis by suppressing CHOP (Fig. 6A).

We subsequently identified that XBP1 splicing is an oscillating phenomenon that has a signaling crosstalk with the eIF2α – p-eIF2α axis at various time points in regulating PRR to control protein synthesis while also facilitating ERAD in conjunction with ATF6α (Figs. 6C and 5). At 3 h, there is comparable expression of XBP1 (u) and XBP1 (s), transitions to reduced XBP1 (u) and sustained XBP1 (s) at 6 h, resorts back to equal XBP1 (u) and XBP1 (s) levels at 12 h. At 24 h of exposure, we observe the strongest PRR activation followed by robust XBP1 splicing (Fig. 6C), which demonstrates a novel feedback loop in the UPR signaling cascade. The temporal activation of PRR and the subsequent signaling feedback between the PERK cascade and XBP1 has been schematically depicted in Fig. 6D as: (i) Ln^3+^ enter the ER lumen via the SERCA pump with La^3+^ exhibiting greater Ca^2+^ mimicry and faster luminal entry when compared to Eu^3+^ and Lu^3+^, (ii) Ln^3+^ accumulation and the augmentation of Ca^2+^ reserve inactivate GRP78, which binds to PERK, thus inhibiting autophosphorylation, (iii) inhibition of PERK autophosphorylation, (iv) inhibition of p-eIF2α as a response to inhibited p-PERK, (v) activation of PRR by suppressing eIF2α in response to inhibited p-eIF2α, (vi) XBP1 splicing acts as a PRR regulator, which also alleviates ERS by degrading proteins via ERAD, (vii) eventual downstream inhibition of CHOP led to apoptotic avoidance in HSAEC cells in response to Ln^3+^.

## Discussion

The hallmark of ERS is unbridled protein synthesis, as the ER employs the UPR pathway to control total protein synthesis by producing necessary enzymes that promote protein folding, suppress protein synthesis, and degrade excess proteins until proteostasis is restored (*74*). Through this process, the pathway also evaluates the cell’s ability to perform this function effectively, and when the ER finds the cell to be compromised, it determines its fate by causing an apoptotic or cytoprotective response to stimuli (*87*, *88*). Recent investigations have demonstrated the importance of Ca^2+^ in the effective performance of the UPR in restoring proteostasis via inhibiting Ca^2+^ pumps and channels, such as SERCA and inositol-1,4,5-trisphosphate receptor [InsP_3_R]/ryanodine receptor [RyR], respectively (*34*, *89–92*, *79*).

In our study, we investigated the temporal dynamics of Ln^3+^-induced Ca^2+^ perturbation in rewiring the UPR to restore proteostasis. Ln^3+^ have ionic radii similar to Ca^2+^ with small variations, wherein earlier Ln^3+^ are closer to Ca^2+^ compared to later Ln^3+^ (*10*, *14*, *15*). Leveraging this, we aimed to capture the unique UPR activities associated with Ca^2+^ surge-purge and dynamics attributed to the slight differences in the atomic similarity of Ln^3+^ to Ca^2+^. Moreover, Ca^2+^ homeostasis investigations have majorly been limited to cardiac, skeletal, neuronal, and muscular models with minimal studies that report on Ca^2+^ homeostasis of lung models (*28*, *29*, *56*, *93*). Therefore, we chose to extend the role of Ca^2+^ homeostasis to lung models by comparing a human cancer lung cell line (A549) (representing a diseased UPR system) to a primary human lung cell line (HSAEC) (representing a healthy UPR system). By investigating the temporal dynamics of Ca^2+^ homeostasis using a Ca^2+^ mimic (Ln^3+^) instead of inhibiting Ca^2+^ pumps and channels, we were able to gain cognizance on the kinetics of Ca^2+^ homeostasis and its causal role on the UPR, which has been one of the most important limiting factors towards our understanding of proteostasis. Moreover, these cell lines were selected because cancer cells intrinsically exhibit downregulated Ca²⁺ pumping (*27*), whereas primary cells generally possess a more robust Ca²⁺ transport, which enabled us to compare between cells with compromised Ca²⁺ homeostasis and those with intact homeostatic regulation.

PERK and IRE1α are ER sensor proteins that respond to ERS via their respective phosphorylation events to activate the UPR cascade. We observed that 24 h Ln^3+^ exposure to A549 cells led to the phosphorylation of PERK and IRE1α, whereas in HSAEC cells their phosphorylation was generally limited (Fig. 1). This suggested a toxic ERS was introduced to A549 cells by Ln^3+^, while leading to a hormetic response by HSAEC cells. We further validated the intensity of ERS by quantifying phosphorylation of ER sensor proteins PERK and IRE1α. A549 cells were more susceptible to elevated Ln^3+^-induced ERS with higher phosphorylation ratios compared to HSAEC cells (Tables S1 and S2). To validate this dichotomy, we probed Ln^3+^-induced cell-type-specific cytotoxicity/cytoprotection at a cellular and molecular level using flow cytometry to visualize apoptosis/necrosis and western blot analysis to study the pro-apoptosis transcription factor CHOP protein expression, respectively (Fig. 2). Ln^3+^ caused apoptosis in A549 cells, as revealed by both techniques, whereas Ln^3+^ suppressed and/or inhibited CHOP expression in HSAEC cells, which was also evidenced by flow cytometry results that showed apoptotic avoidance for La^3+^ at IC_50_ and Lu^3+^ at both doses, while Eu^3+^ treatment led to necrosis.

We subsequently investigated the central machinery that is responsible for causing ERS, which is the regulation of protein translation. This system is predominantly controlled by eIF2α and its phosphorylated isoform, which initiates and attenuates protein translation, respectively. In A549 cells exposed to Ln^3+^ for 24 h, we observed a sustained eIF2α expression with suppressed or inhibited p-eIF2α expression, which led to ineffective control over protein translation at 24 h exposure time point that exacerbated at 48 h recovery time point with an increase in global protein concentration, as characterized by BCA assay (Figs. 3A, 3C, and 3E). Furthermore, SUnSET assay also demonstrated at 24 h exposure Ln^3+^ at IC_20_ led to rich protein translation while at IC_50_ there was a decrease in nascent protein synthesis (Fig. 3G). In HSAEC cells exposed to Ln^3+^ for 24 h, we identified an unobserved mechanism of protein translation regulation characterized by the suppression of both eIF2α and p-eIF2α, specifically when the cells were exposed to La^3+^ at both doses, Eu^3+^ at IC_50_, and Lu^3+^ at IC_20_, which we have termed as proteostasis restoration response (PRR). BCA assay demonstrated that global protein concentrations did not increase at both 24 h exposure and 48 h recovery time points (Figs. 3B, 3D, and 3F). Furthermore, SUnSET assay demonstrated significant reduction of nascent protein synthesis when the cells were exposed to Ln^3+^ at IC_50_ for 24 h and a reduced protein synthesis relative to control under IC_20_ exposure (Fig. 3H). Moreover, the protein synthesis levels of HSAEC cells exposed to Ln^3+^ at IC_20_ were not only less than A549 cells exposed to Ln^3+^ at IC_20_ but also IC_50_. We further investigated the temporal regulation of PRR at successive recovery time points in HSAEC cells exposed to La^3+^ at the IC_50_ concentration with the supplementation of 500 µM Ca^2+^, to determine whether PRR activation was driven by Ca²⁺ replete or deplete (Fig. 3I). We observe that exposure to 500 µM Ca^2+^ inhibited p-eIF2α, similar to most Ln^3+^ exposure, suggesting the inhibition to be influenced by Ca^2+^ and/or Ca^2+^ mimicking feature of Ln^3+^, thus activating PRR (Figs. 3I and S6). Our analysis at different recovery time points in HSAEC cells revealed that PRR is an immediate response to Ln^3+^-induced Ca^2+^ perturbation, which is followed by ISR to facilitate proteostasis. BCA assays confirmed this trend at the phenotype level: total protein concentration peaked at 24 h of recovery, then declined and returned to control levels by 96 h, indicating proteostasis restoration.

Moreover, under the combined exposure to La^3+^ IC_50_ + Ca^2+^, HSAEC cells exhibited PRR, suggesting that it is a feature associated with the replete of Ca^2+^, which was also confirmed by the suppression of GRP78. The inactivation of GRP78 is a feature associated with the replenishment of Ca^2+^ homeostasis, which was also observed with A549 cells exposed to Ln^3+^ + 500 µM Ca^2+^ (Fig. S6). GRP78 possibly recognizes Eu^3+^ and Lu^3+^ to possess less similarity to Ca^2+^ compared to La^3+^, which seems to only purge La^3+^ at IC_50_ but not at IC_20_ when supplemented with Ca^2+^. ICP-OES elemental analysis confirmed the purge of Ca^2+^ in A549 cells and the surge of Ca^2+^ in HSAEC cells almost equally in response to La^3+^, Eu^3+^, and Lu^3+^ exposure, while La^3+^ exposure did not affect Ca^2+^ homeostasis as much in A549 cells (Fig. 4D). Moreover, it demonstrated the ability of HSAEC cells to better retain Ln^3+^ compared to A549 cells.

Further, the surge of Ca^2+^ via La^3+^ exposure was observed from the functional exhaustion and suppression of SERCA2 ATPase, whereas the purge of Ca^2+^ regulated by Ln^3+^-induced Ca^2+^ surge was identified by the increase in µ-Calpain expression levels, as seen with single Eu^3+^ and Lu^3+^ exposure (Fig. 4A). This feature was significantly more prominent in A549 cells exposed to La^3+^ IC_50_ + Ca^2+^ as well as both doses of Eu^3+^ and Lu^3+^ supplemented with Ca^2+^ (Fig. S6). The supplementation demonstrates that while purging Ln^3+^ out, the excess Ca^2+^ supplementation replenishes the Ca^2+^ reserve, thereby inactivating GRP78. We confirmed that this inactivation is associated with Ca^2+^ replete and not Mg^2+^ by analyzing ATF6α cleavage, which is an ERS hallmark. We observed Ca^2+^ supplementation inhibited cleavage, whereas with Mg^2+^ supplementation there is basal ERS (Fig. S7). In HSAEC cells, Ln^3+^ exposure promoted Ca^2+^ homeostasis, as seen from the Ca^2+^ ratio and ICP-OES (Figs. S8 and 4D), which is attributed to the fact that cancerous A549 cells have a downregulated Ca^2+^ homeostasis whereas primary HSAEC cells avoid this condition.

To distinguish the mechanism by which cells program either cytotoxic or cytoprotective response to 24 h Ln^3+^ stimulus, we characterized ATF6α cleavage and XBP1 splicing (XBP1 (s)) (Fig. 5) in activating ERAD, which promotes the degradation of excessively synthesized proteins to alleviate ERS. In HSAEC cells, we observed the total conversion of XBP1 (u) to XBP1 (s) to activate ERAD in conjunction with ATF6α cleavage. Likewise, we attribute robust control over protein production via the activation of PRR, ISR, and ERAD to promote cytoprotection of HSAEC cells in response to Ln^3+^ exposure. Whereas in A549 cells, reduced ATF6α cleavage along with inhibited XBP1 (u) and suppressed XBP1 (s) as a result of Ln^3+^ exposure was attributed to the ERS-induced apoptosis. Moreover, the combined exposure with Ca^2+^ in A549 cells confirmed that the preservation of uncleaved ATF6α is attributed to the replenishment of Ca^2+^ homeostasis (Fig. S7), which was similar to the single exposure to Lu^3+^ at IC_20_ in HSAEC cells. Preservation of uncleaved ATF6α also restores XBP1 expression to basal levels (Fig. 5C).

Tying it all together, Fig. 6 demonstrates the temporal dynamics of Ln^3+^ exposure in activating PRR in HSAEC cells by comparing La^3+^ at IC_50_ and Lu^3+^ at IC_20_. La^3+^ induced a rapid biological response within 3h of exposure, which led to PRR getting activated whereas with Lu^3+^, it took over 6 h for the cells to demonstrate similar response to La^3+^. Fig. 6D schematically illustrates the mechanism by which various Ln^3+^ mimic endogenous Ca^2+^ and perturb their homeostasis and modulate the UPR. La^3+^ rapidly accumulates in the ER lumen to mimic Ca^2+^ repletion, whereas Eu^3+^ and Lu^3+^ drive a cytosolic Ca^2+^ purge mediated by GRP78 sensing (Figs. 6A and 6B). However, in A549 cancer cells, sustained La^3+^ exposure leads to the functional exhaustion of SERCA2 ATPase, terminating further transport of Ca^2+^ and Ln^3+^; by contrast, SERCA2-mediated pumping persists under Eu^3+^ and Lu^3+^ exposures, contributing to a pronounced cytosolic Ca^2+^ purge (Figs. 4 and S6). In HSAEC cells, the augmentation of the Ca^2+^ reserve keeps GRP78 bound to ER sensor proteins like PERK, blocking PERK autophosphorylation and kinase activities (Figs. 6A and 6B). This GRP78-gated mechanism initiates PRR to rapidly shut down nascent protein synthesis via the inhibition of protein translation mediators eIF2α and p-eIF2α (Fig. 6B). Downstream, XBP1 mRNA splicing serves as a vital feedback hub that coordinates PRR with ERAD machinery to degrade excess proteins and restore proteostasis (Fig. 6C). Ultimately, this coordinated response suppresses CHOP expression, rescuing HSAEC cells from ER stress-induced apoptosis (Fig. 6B).

## Conclusion

In this work, we investigated how various Ln^3+^ can allow us to capture the dynamics of nuanced biological responses associated with Ca^2+^ homeostasis. Ln^3+^ exposure was shown to perturb and/or promote Ca^2+^ homeostasis in a cell-type-specific manner to cause ERS or alleviate ERS, which induces a cytotoxic or cytoprotective response, respectively. ISR has long been recognized as the primary mechanism for inhibiting protein translation within the UPR cascade. We identified a new mode of regulation of protein translation, coined as proteostasis restoration response (PRR) that demonstrates to be more effective at inhibiting global protein synthesis to restore proteostasis. Temporal dynamic investigations allowed us to characterize this new phenomenon, which showed that its activation is regulated by XBP1 splicing and the HSAEC cells move from PRR to ISR to facilitate continued proteostasis. Moreover, we confirmed that PRR is attributed to the replete of Ca^2+^ via Ln^3+^ exposure as well as its cytoprotective role from the inactivation of GRP78, which in turn can inhibit the phosphorylation of PERK and IRE1α as well as ATF6 cleavage and prevent CHOP expression, thus inducing apoptotic avoidance. In the future, we hope to understand the ability cells possess in differentiating Ln^3+^ and generating nuanced biological responses as well as investigating Ln^3+^ ability to perturb Ca^2+^ homeostasis in other *in-vitro* and *in-vivo* models targeting diseases associated with unbridled protein synthesis and accumulation to determine the feasibility of Ln^3+^-induced PRR. Moreover, it would be of interest to investigate the modulation of UPR in patients who have been exposed to GBCA and Ln^3+^-based radiation therapy.

## Methods

### Reagents

All reagents were obtained commercially and used as received unless otherwise noted, including Dulbecco’s modified Eagle’s medium (Gibco), fetal bovine serum (Cytiva), L-glutamine (Gibco), and Pen Strep (Gibco), phosphate buffer saline pH 7.4 (PBS) (Gibco), airway epithelial cell basal medium (PCS-300-030, ATCC), bronchial epithelial cell growth kit (PCS-300-040, ATCC), trypsin-EDTA (25%), lanthanum(III) chloride heptahydrate (Alfa Aesar), europium(III) chloride hexahydrate (Sigma-Aldrich), lutetium(III) chloride anhydrous (received from Dr. Federico Moretti), puromycin (Sigma-Aldrich), RIPA lysis and extraction buffer (ThermoFisher), Halt protease and phosphatase inhibitor cocktail (ThermoFisher), 2-mercaptoethanol (Bio-Rad), 2x Laemmli buffer (Bio-Rad), FITC Annexin V apoptosis detection kit with PI (BioLegend), MTT (Sigma-Aldrich), Pierce™ BCA Protein Assay Kit (Thermo Fisher), 10X Tris/Glycine/SDS buffer (Bio-Rad), 10X Tris/Glycine (Bio-Rad), 20x TBST wash buffer (ThermoFisher), 10% Blocker BSA in PBS (ThermoFisher), Ponceau S, Electrophoresis Grade (Fisher Scientific). TruQ^®^ Multi-Element Standard, 2% HNO_3_ matrix (PerkinElmer), TruQ^®^ VIS Wavecal Solution, 2% HNO_3_ matrix (PerkinElmer), Indium Standard for ICP, 2% HNO_3_ matrix (VWR Chemicals), Rare Earth Element Mix for ICP, 2% HNO_3_ matrix (Supelco). Primary antibodies against GRP78/BiP [1:1000], IRE1ɑ [1:1000], p-IRE1ɑ [1:1000], PERK [1:1000], p-PERK [1:500], ATF6ɑ [1:1000], XBP1 (u/s) [1:1000], eIF2ɑ [1:1000], p-eIF2ɑ [1:1000], CHOP [1:1000], SERCA2 ATPase [1:500], Calreticulin [1:1000], μ-Calpain [1:5000] were purchased from ThermoFisher Scientific, and Anti-Puromycin clone 12D10 [1:10000] was purchased from Sigma-Aldrich. ScanLater Eu-labeled anti-rabbit and anti-mouse secondary antibodies [1:5000] were purchased from Molecular Devices. Immunoblot-PVDF membranes purchased from Bio-Rad were used for all western blot experiments.

### Cell Lines

Human carcinoma A549 and HSAEC primary cell lines were procured from American Type Culture Collection (ATCC). Cells were maintained at 37 °C in an incubator with a controlled atmosphere of 95% air and 5% CO_2_.

### Cell Viability Assay

Cells (1 x 10^5^) were plated in 96-well plates for 20 h before exposure to Ln^3^+ treatment media (0 µM–10000 µM) for 24 h. The MTT dye was dissolved in PBS at 5 mg/mL concentration, and the media was replaced in each well with 10 µL of MTT solution and incubated in the dark for 4 h at 37 ^°^C and 5% CO_2_. Plates were analyzed using a SpectraMax iD5 spectrophotometer with optical density reading at 570 nm.

### Total Protein Quantification

Cells (3 x 10^5^) were plated in 6-well plates and exposed to IC_50_ and IC_20_ Ln^3+^ for 24 h. In the case of recovery experiments, the treatment media was replaced with complete media (without Ln^3+^) and the cells were left to recover for specified durations (with daily media changes). After reaching selected time points, cells were lysed with 60 µL of lysis buffer (RIPA buffer with protease and phosphatase inhibitor cocktail diluted to 1x) and collected using a cell scraper. The solutions were then subjected to a vortex shaker for 5 minutes and centrifuged at 13000 RPM for 15 minutes at 4 °C. Protein samples were subsequently quantified using the ThermoFisher Pierce BCA Protein assay kit (Catalog number 23225).

### Flow Cytometry

1 x 10^6^ cells were plated in 6-well plates and exposed to IC_50_ and IC_20_ Ln^3+^ for 24 h. Hydrogen peroxide treatment was used as positive control and cells were exposed to 1 mM of H_2_O_2_ for 2 h. Cells were washed, trypsinized, and pelletized before preparing the sample for apoptosis/necrosis flow cytometry analysis as per the manufacturer’s protocol. Cells were incubated for 15 min under constant rocking in the dark before being analyzed on an Agilent Novocyte flow cytometer.

### ICP-OES

Cell pellets containing 1 x 10^6^ cells from four different treatment conditions (control, IC_50_ La^3+^, IC_20_ Eu^3+^, IC_50_ Lu^3+^) were digested in 200 μL of 70% HNO_3_ and 200 μL of H_2_O_2_ overnight at room temperature in triplicate. Following digestion, 70 μL aliquots were removed from each and diluted to 7 mL with 2% HNO_3_ containing indium internal standard (10 μg/mL final concentration) for each sample in triplicate. Elemental concentrations of Ca (317.933 nm), La (379.478 nm), Eu (381.967 nm), and Lu (261.542 nm) in the samples were quantified by axial-view ICP-OES (Avio 500, PerkinElmer) analysis with default plasma, nebulizer, and peristaltic pump settings. All samples were analyzed in instrumental triplicate. Calibration standards for ICP-OES were prepared from multi-element and rare earth element stocks ranging from 0-10 μg/mL of the metals of interest. All samples, standards, and procedural blanks were prepared to contain 10 μg/mL indium internal standard to correct for internal drift and a constant 2% HNO_3_ matrix to minimize background shifts.

### Western Blot

Protein samples (20-30 µg) were homogenized with loading dye (2x Laemmli buffer with 2-mercaptoethanol) in a 1:1 ratio and heated at 96 °C for 5 min. The denatured samples were then loaded in specific gels (12% for <50 kDa, 10% for 50-100 kDa, 7.5% for >100 kDa). Gels were initially subjected to 80 V for 30 min, and subsequently to 100 V for 1 h. Proteins were then transferred onto Immun-Blot PVDF Membranes (which were methanol-activated) at 110 V for 60-90 min (depending on the mass of the protein of interest). Membranes were incubated in 5% BSA for 1 h before subsequent incubation with primary antibodies overnight under constant rocking at 4 °C. Membranes were then washed with 1X TBST wash buffer and incubated with the secondary antibody for 2 h. Membranes were washed before being scanned on a SpectraMax iD5 with Enhanced TRF Module.

## Conflict of Interest

The authors declare no competing interests.

## Acknowledgement

This work was supported by grants from the Department of Defense (W81XWH-21–1-0984) and the National Institutes of Health, National Institute of Allergy and Infectious Diseases (1P01AI165380-01), through the Alliance for Radiological Exposures and Mitigation Science, and was performed at the Lawrence Berkeley National Laboratory, a U.S. Department of Energy National Laboratory, under contract no. DE-AC02-05CH11231.

## Notes

### Competing Interest Statement

The authors have declared no competing interest.

