## Supplementary material for "Temporal Dynamics of the Unfolded Protein Response Following Lanthanide-Induced Calcium Perturbation Reveal a Non-Canonical Proteostasis Restoration Response": Supllementary materials

[1] Chemical Sciences Division, Lawrence Berkeley National Laboratory, Berkeley, CA 94720 USA
[2] Department of Chemistry, University of California, Berkeley, CA 94720, USA
[3] Department of Nuclear Engineering, University of California, Berkeley, CA 94720, USA
[4] Department of Bioengineering, University of California, Berkeley, CA 94720, USA
[*] Corresponding author. Email: abergel@berkeley.edu


#### **Supplementary Information**

### Table of Contents



1. Supplementary Figures ... 3
   - Fig. S1 ... 3
   - Fig. S2 ... 4
   - Fig. S3 ... 4
   - Fig. S4 ... 5
   - Fig. S5 ... 5
   - Fig. S6 ... 6
   - Fig. S7 ... 6
   - Fig. S8 ... 7
2. Supplementary Tables ... 7
   - Table S1. ... 7
   - Table S2. ... 8
   - Table S3. ... 8
   - Table S4. ... 8
3. Western Blot Analysis in Triplicates ... 8
   - Fig. 1A ... 9
   - Fig. 1C ... 10
   - Fig. 2A ... 11
   - Fig. 3A and 3B ... 12
   - Fig. 3G ... 13
   - Fig. 3H ... 13
   - Fig. 3I ... 14
   - Figs. 4A and 4C ... 15
   - Fig. 5A ... 16
   - Fig. 5C ... 17
   - Fig. 6A ... 17
   - Fig. 6B ... 18
   - Fig. 6C ... 19
   - Fig. S3 ... 20

### 1. Supplementary Figures

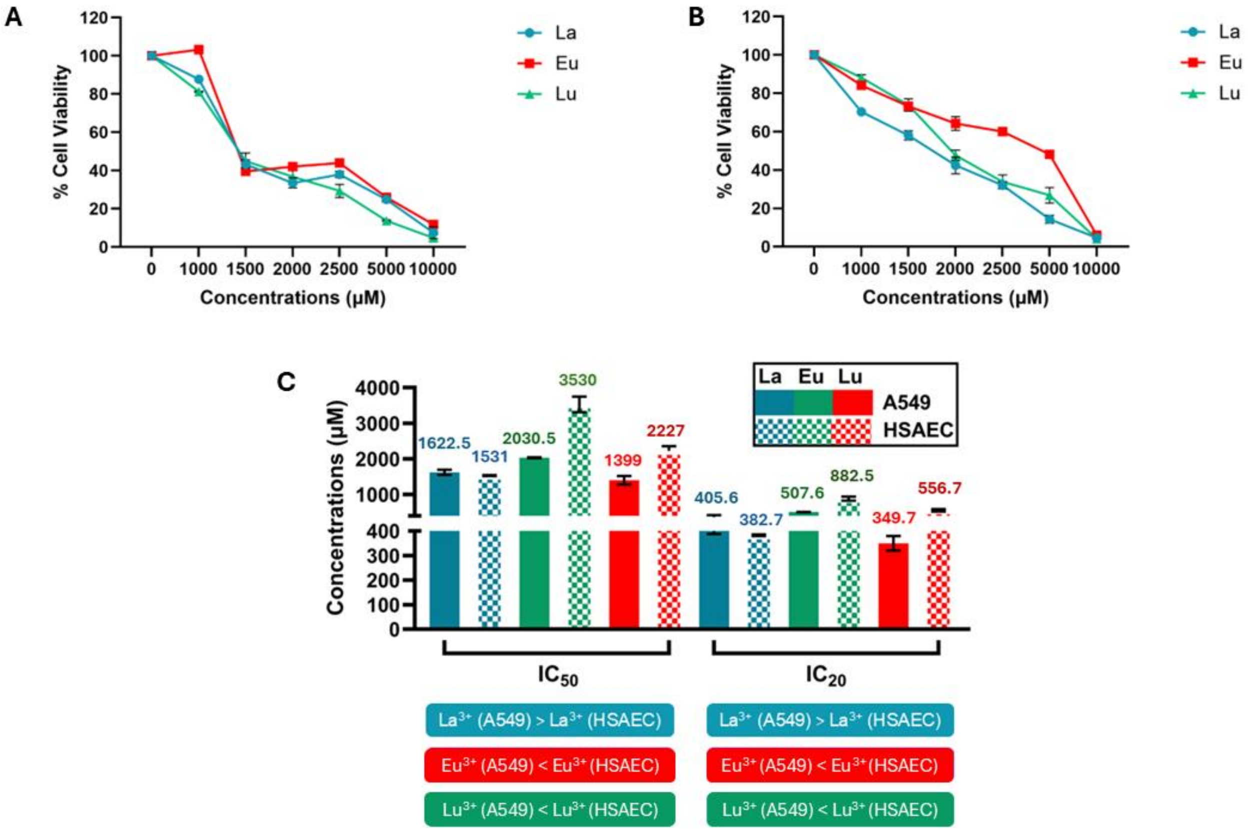


**Fig. S1** (A) MTT assay of A549 cells exposed to $Ln^{3+}$. (B) MTT assay of HSAEC cells exposed to $Ln^{3+}$. (C) Comparing the trend in $Ln^{3+}$ cytotoxicity between A549 and HSAEC cells. Data are presented as mean ± SD (n = 6).

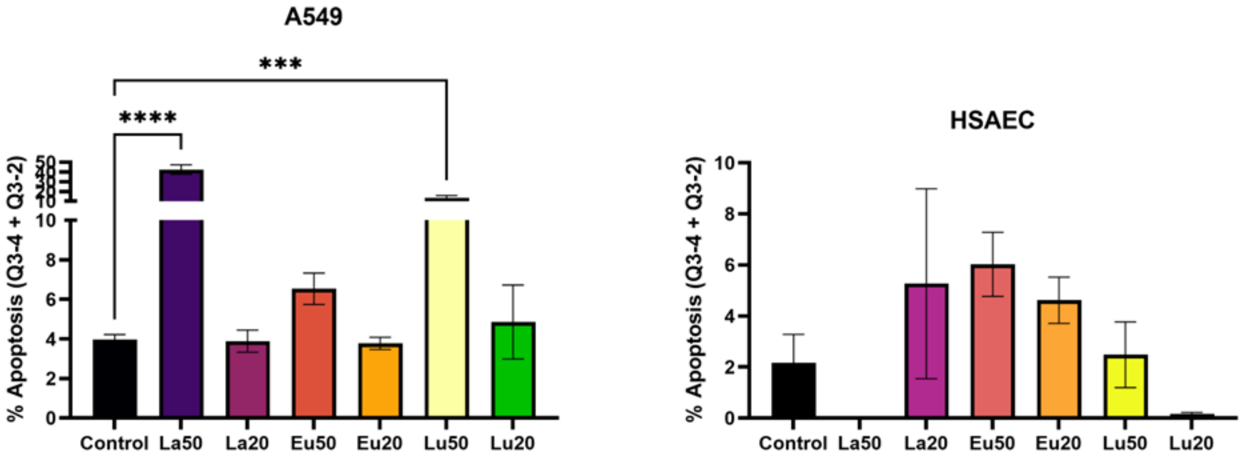


**Fig. S2** Flow cytometry of A549 and HSAEC cells exposed to $Ln^{3+}$ at $IC_{50}$ and $IC_{20}$ quantified as the sum of quadrants Q3-4 and Q3-2, which represent early and late apoptosis. Data are presented as mean ± SD (n = 3).

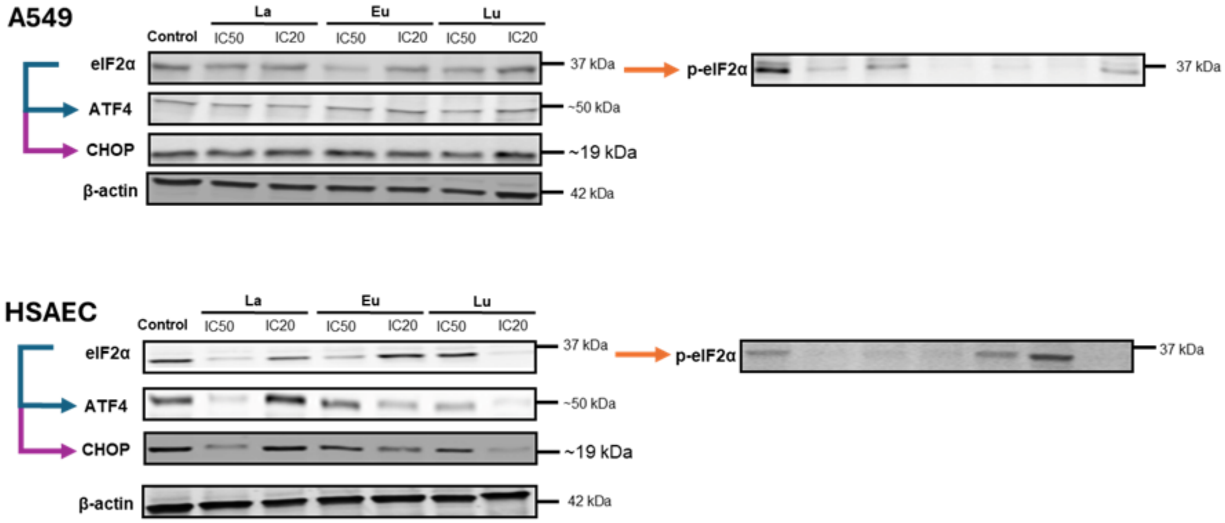


**Fig. S3** Western blot representation of eIF2α having autonomy in regulating ATF4 and CHOP expression in A549 and HSAEC cells.

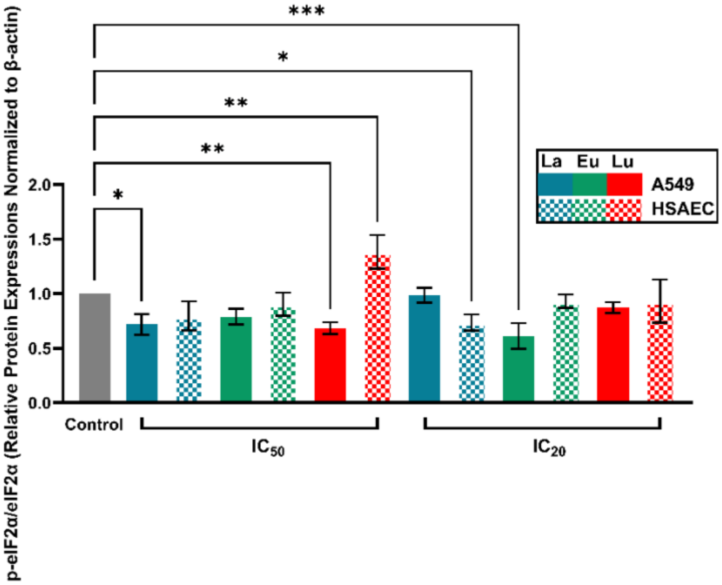


**Fig. S4** Protein translation ratio (p-eIF2α/eIF2α) obtained after quantifying individual protein expression (normalized to β-actin) levels. A one-way ANOVA with Dunnett’s test was employed to compare treatment conditions to control where * = $p \leq 0.05$, ** = $p \leq 0.01$, and *** = $p \leq 0.001$. Data is presented as mean ± SD (n = 3).

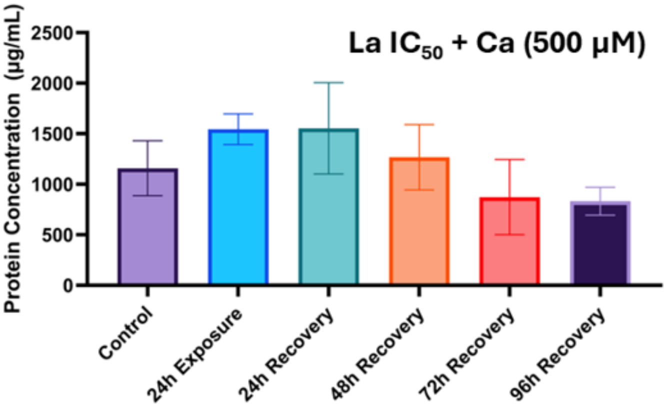


**Fig. S5** BCA assay determining the total protein concentration in HSAEC cells exposed to $La^{3+}$ at $IC_{50}$ + 500µM $Ca^{2+}$ at various time points starting. Data is presented as mean ± SD (n = 3).

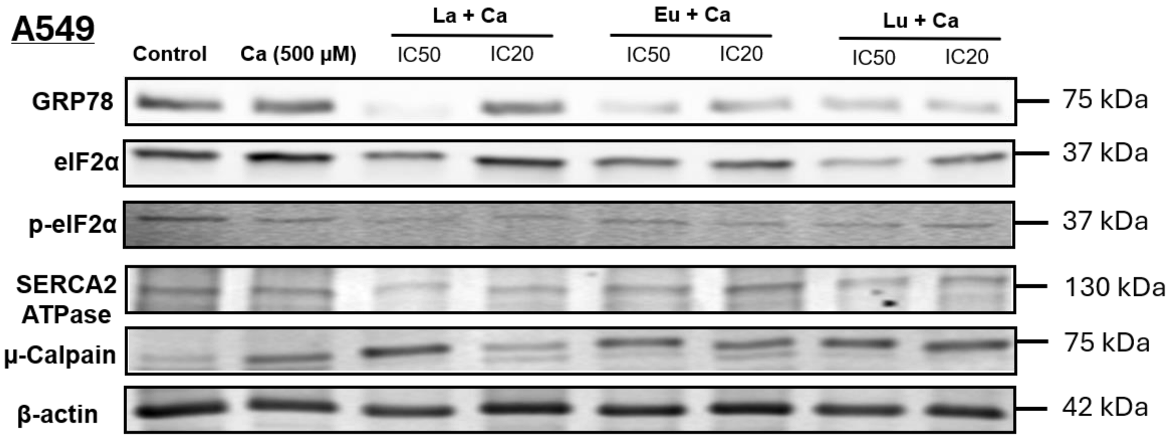


**Fig. S6** Western blot analysis of GRP78, eIF2α, p-eIF2α, SERCA2 ATPase, µ-Calpain, and β-actin of A549 cells exposed to $Ln^{3+}$ + $Ca^{2+}$.

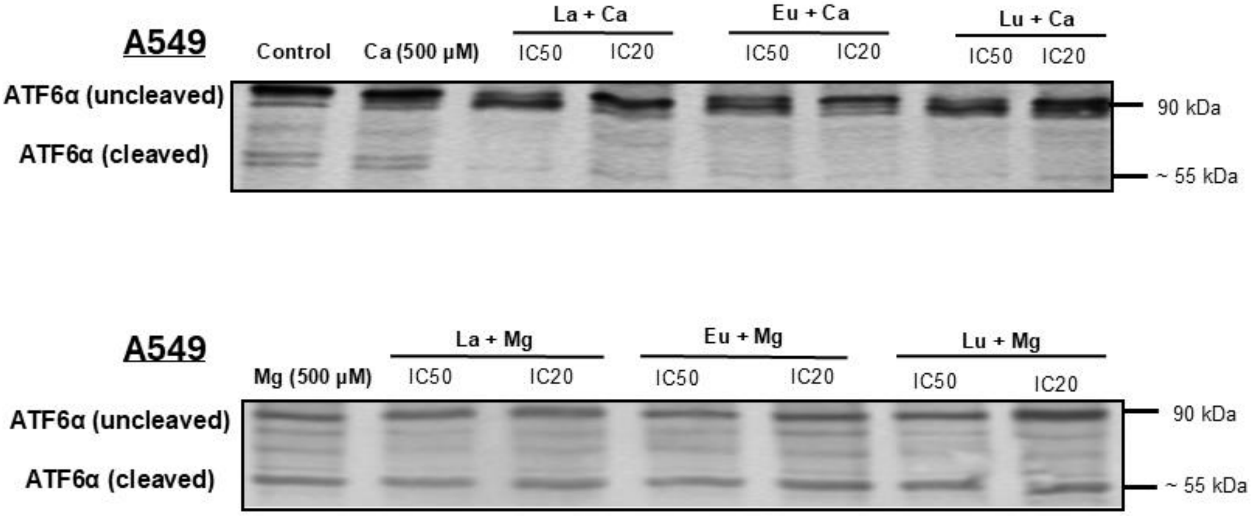


**Fig. S7** Western blot analysis of ATF6α cleaved and uncleaved comparing A549 cells exposed to $Ln^{3+}$ + $Ca^{2+}$ and $Ln^{3+}$ + $Mg^{2+}$.

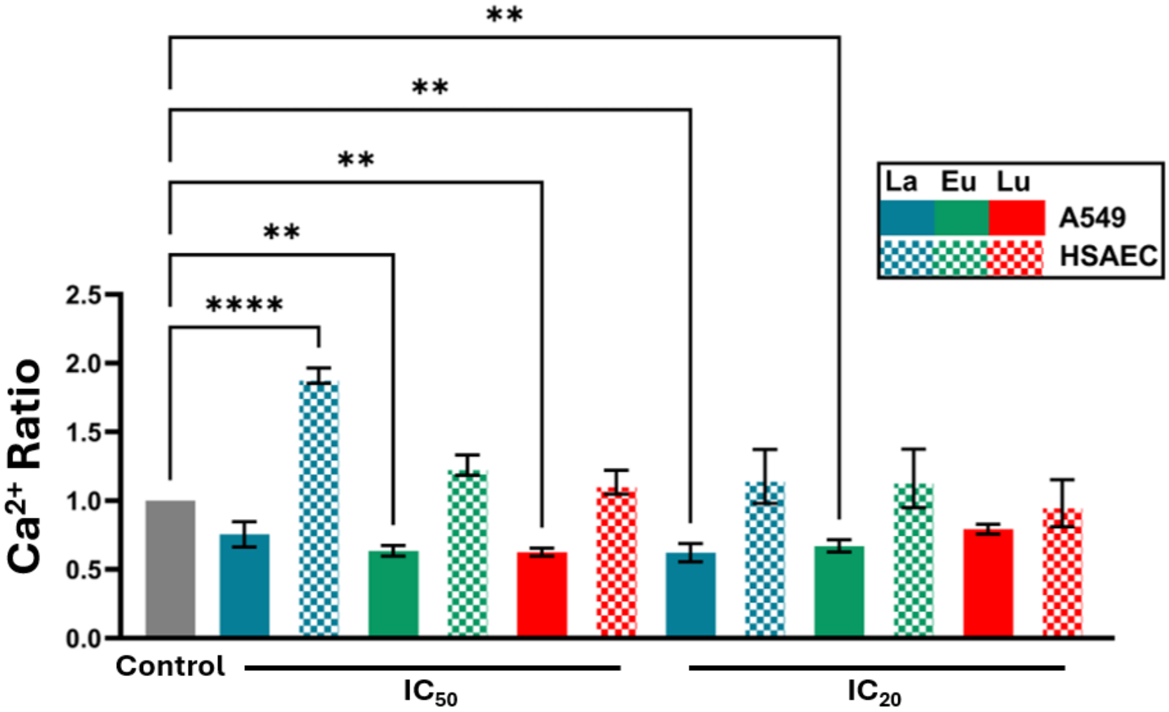


**Fig. S8** $Ca^{2+}$ ratio plotted from quantified protein expressions. Data are presented as mean ± SD. A one-way ANOVA with Dunnett’s test was employed to compare exposure conditions to control where ** = $p \leq 0.01$ and **** = $p \leq 0.0001$ (n=3)

#### 2. Supplementary Tables

| Lanthanide | p-PERK Ratio | |
| --- | --- | --- |
| **La** | **$IC_{50}$** | **$IC_{20}$** |
| | HSAEC < A549 | HSAEC < A549 |
| **Eu** | HSAEC < A549 | HSAEC < A549 |
| **Lu** | HSAEC < A549 | HSAEC < A549 |

**Table S1.** Higher phosphorylation of PERK observed for A549 cells exposed to $Ln^{3+}$ compared to HSAEC cells.

| **Lanthanide** | **p-IRE1α Ratio** | |
| --- | --- | --- |
| **La** | **$IC_{50}$** | **$IC_{20}$** |
| | HSAEC < A549 | HSAEC < A549 |
| **Eu** | HSAEC ~ A549 | HSAEC < A549 |
| **Lu** | HSAEC < A549 | HSAEC < A549 |

**Table S2.** Higher phosphorylation of IRE1α observed for A549 cells exposed to $Ln^{3+}$ compared to HSAEC cells.

| **Lanthanide** | **$Ca^{2+}$ Ratio** | |
| --- | --- | --- |
| **La** | **$IC_{50}$** | **$IC_{20}$** |
| | HSAEC > A549 | HSAEC > A549 |
| **Eu** | HSAEC > A549 | HSAEC > A549 |
| **Lu** | HSAEC > A549 | HSAEC > A549 |

**Table S3.** Comparison of $Ca^{2+}$ ratio between A549 and HSAEC cells exposed to $Ln^{3+}$ at $IC_{50}$ and $IC_{20}$.

| **Lanthanide** | **ATF6 (cleaved)** | |
| --- | --- | --- |
| **La** | **$IC_{50}$** | **$IC_{20}$** |
| | HSAEC ~ A549 | HSAEC ~ A549 |
| **Eu** | HSAEC > A549 | HSAEC ~ A549 |
| **Lu** | HSAEC > A549 | HSAEC < A549 |

**Table S4.** Comparison of ATF6 (cleaved) expressions between A549 and HSAEC cells treated with $Ln^{3+}$ at $IC_{50}$ and $IC_{20}$.

#### 3. Western Blot Analysis in Triplicates

### Fig. 1A

**PERK (A549)**

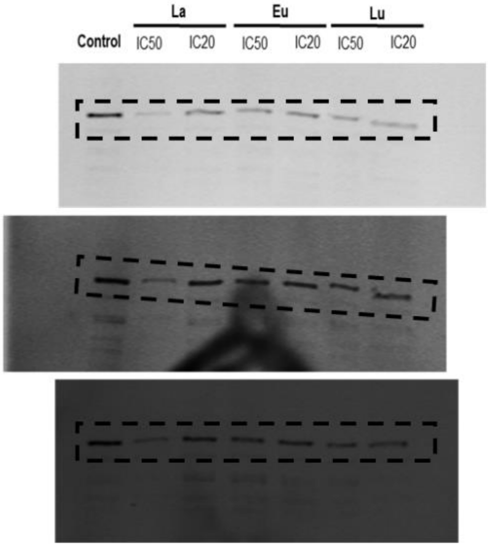


**PERK (HSAEC)**

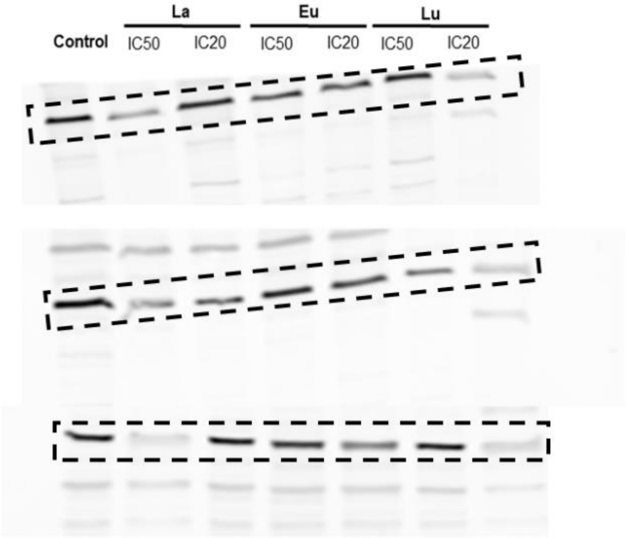


**p-PERK (A549)**

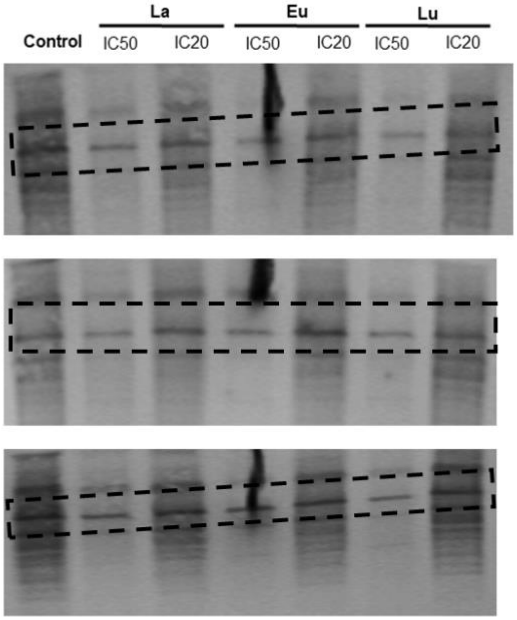


**p-PERK (HSAEC)**

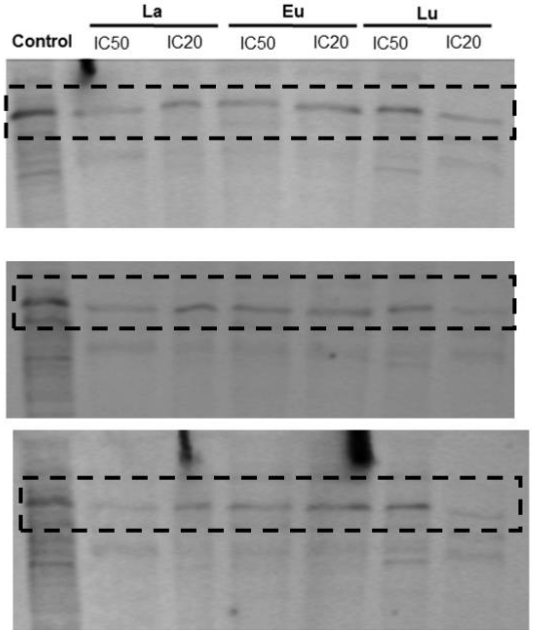

### Fig. 1C

**IRE1α (A549)**

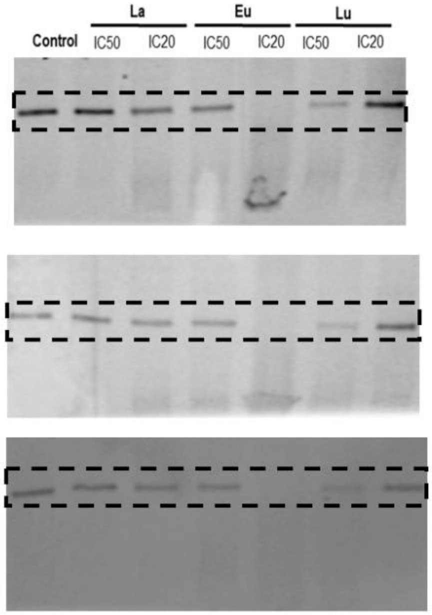


**IRE1α (HSAEC)**

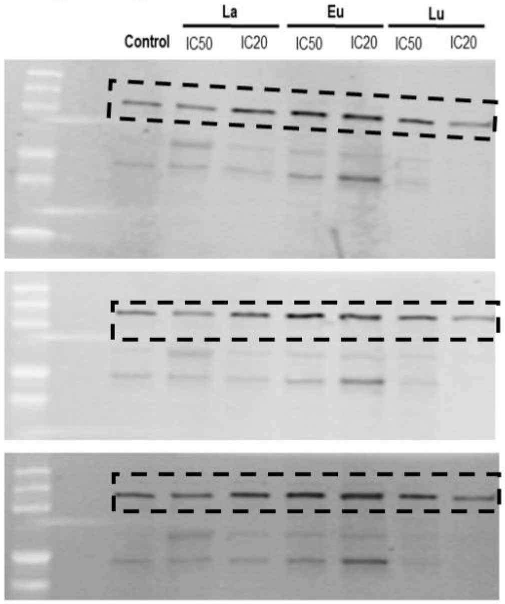


**p-IRE1α (A549)**

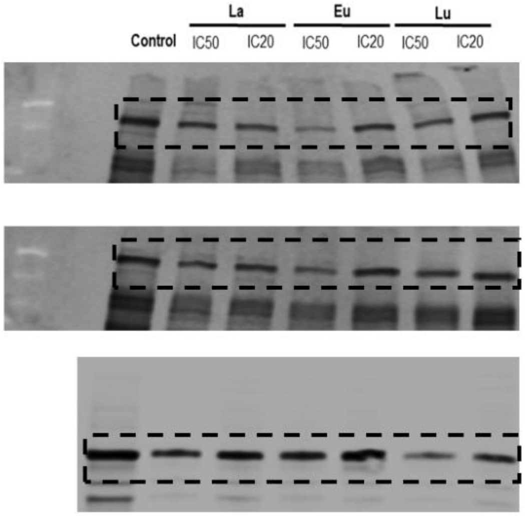


**p-IRE1α (HSAEC)**

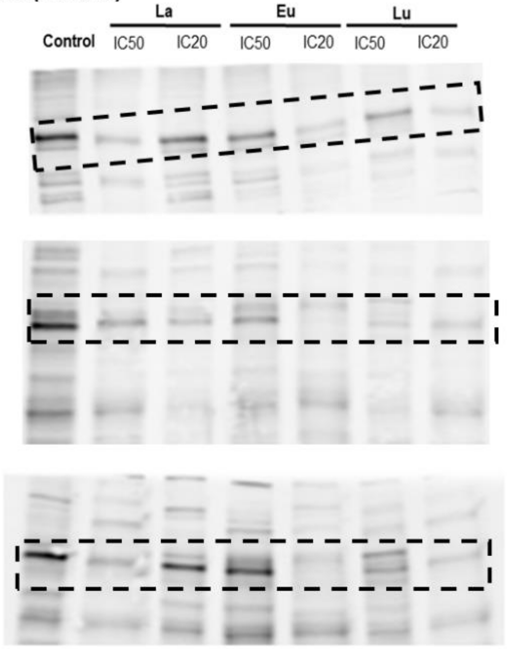

**Fig. 2A**

**GRP78 (A549)**

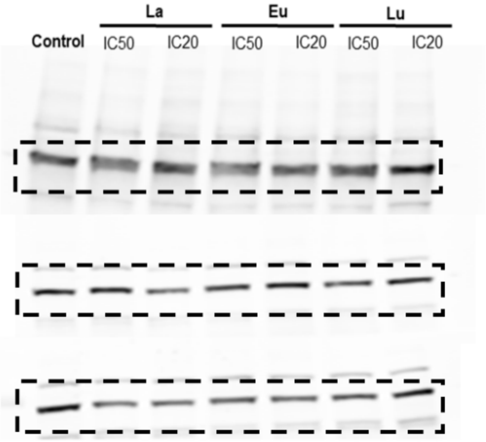


**GRP78 (HSAEC)**

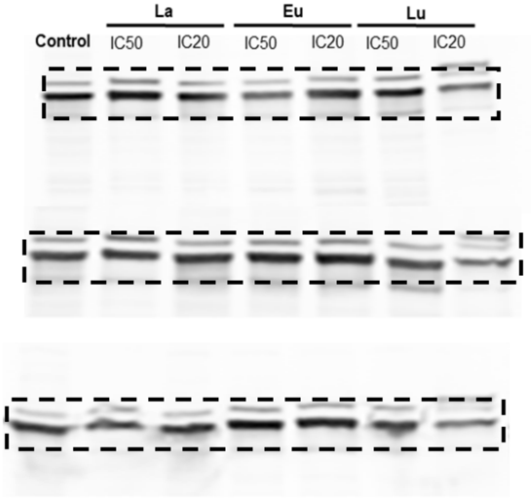


**CHOP (A549)**

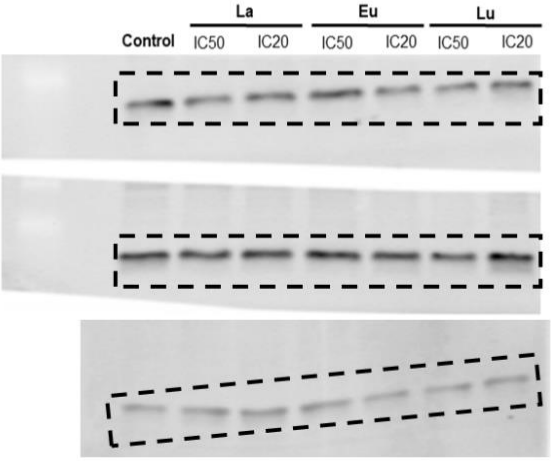


**CHOP (HSAEC)**

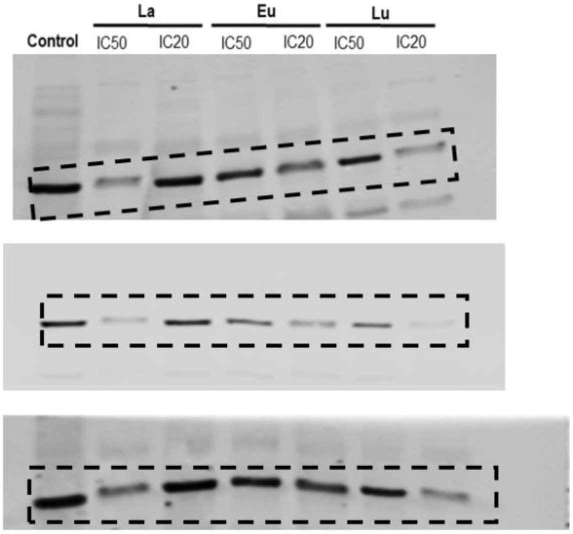

### Fig. 3A and 3B

**eIF2α (A549)**

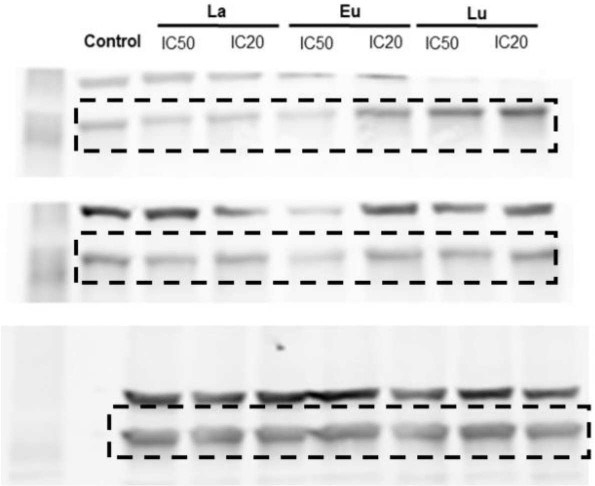


**eIF2α (HSAEC)**

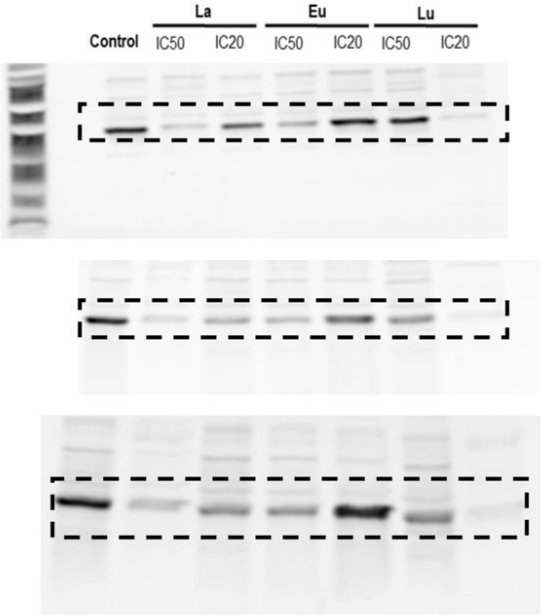


**p-eIF2α (A549)**

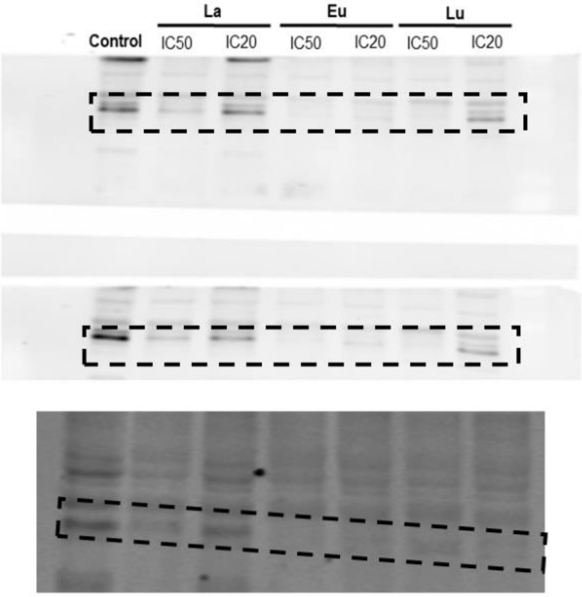


**p-eIF2α (HSAEC)**

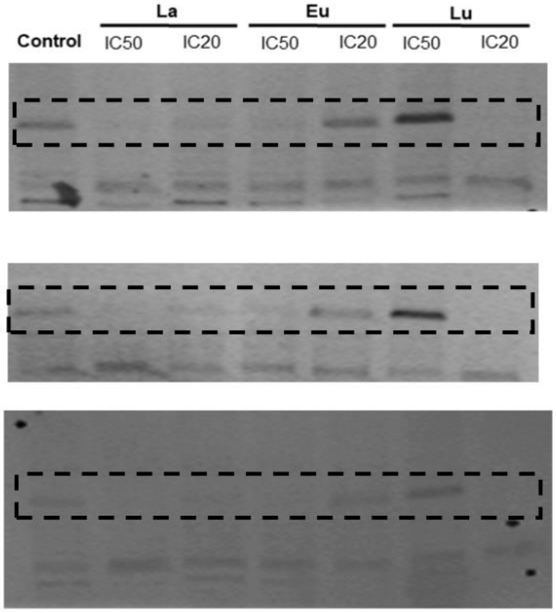

**Fig. 3G**

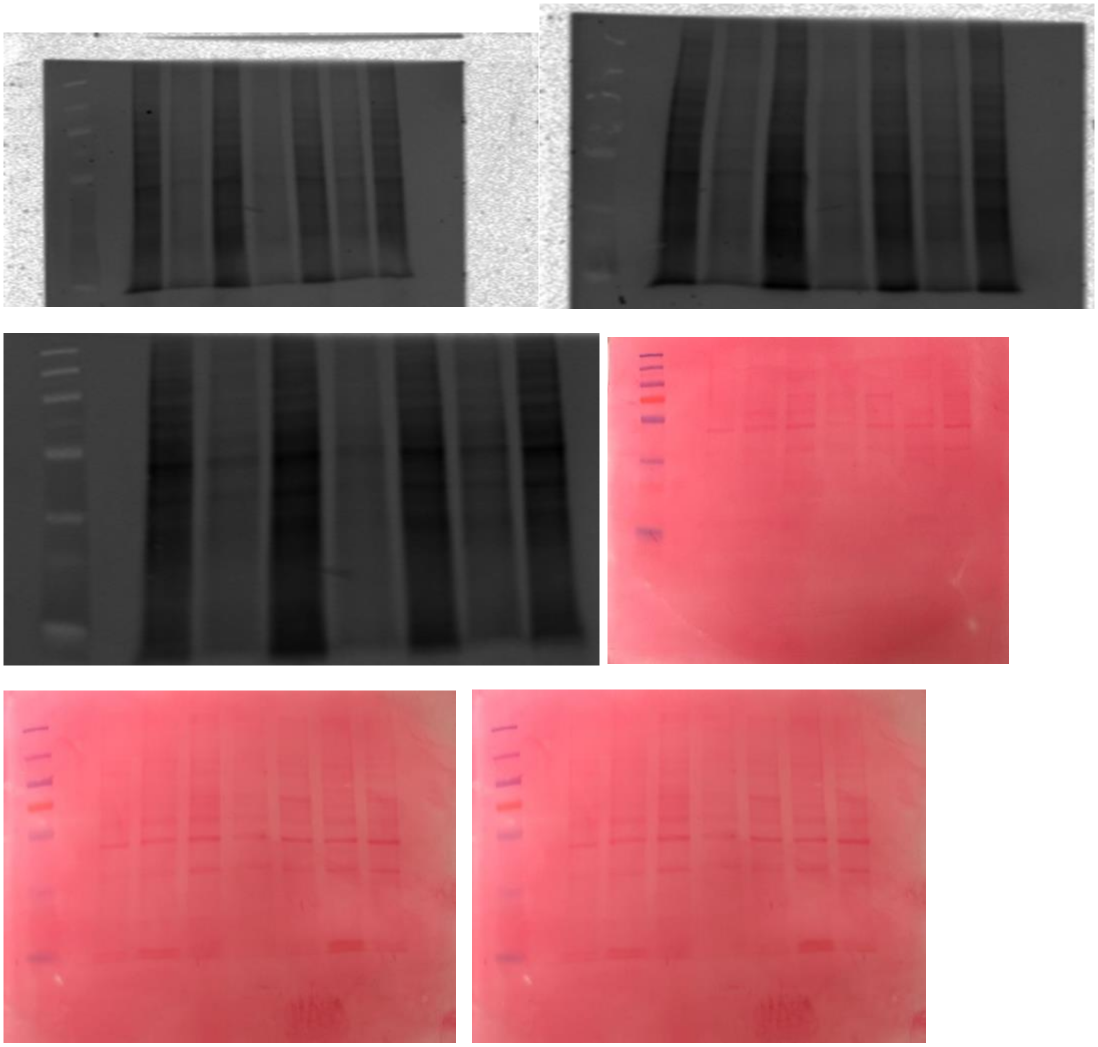

**Fig. 3H**

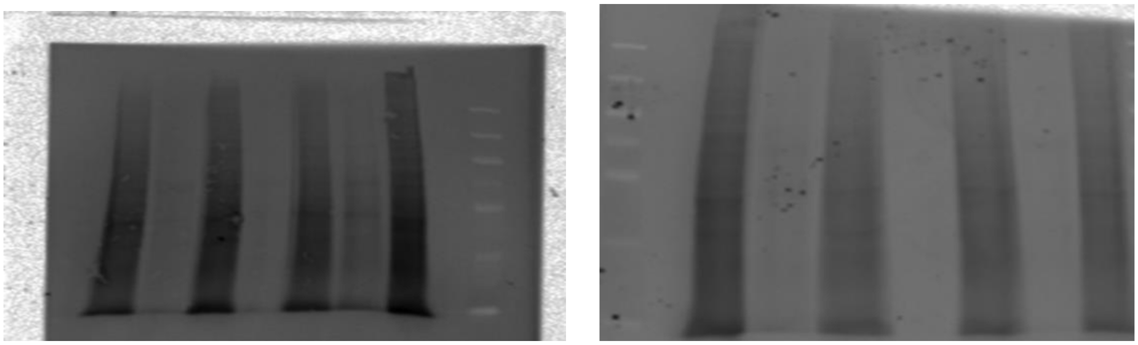

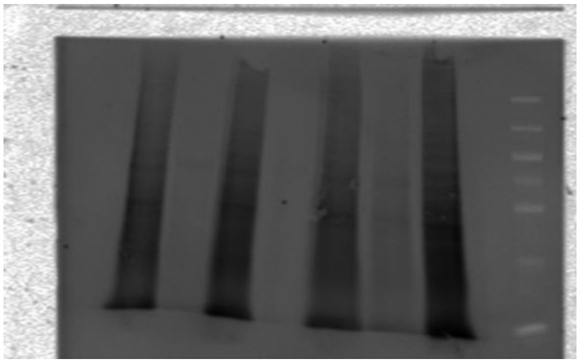

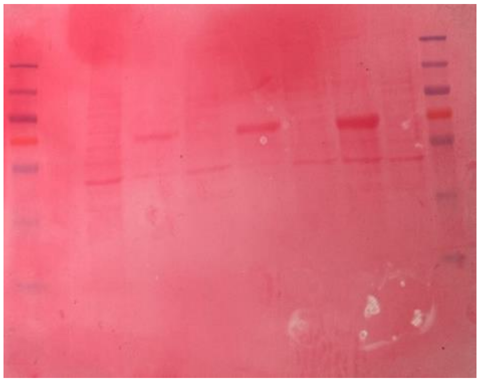

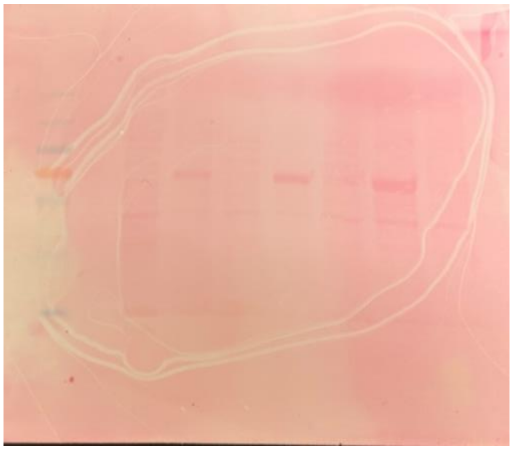

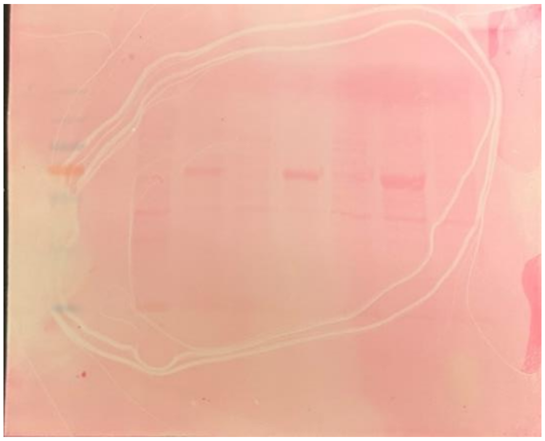

**Fig. 3I**

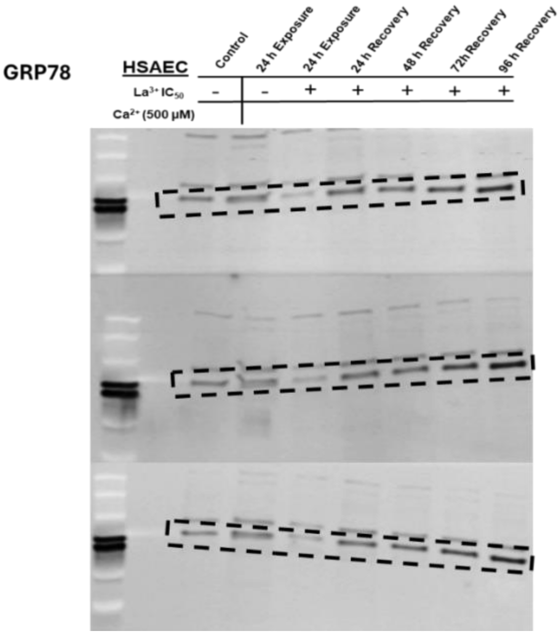

GRP78
HSAEC
Control
24 h Exposure
24 h Exposure
24 h Recovery
48 h Recovery
72h Recovery
96 h Recovery
$La^{3+}$ $IC_{50}$ - - + + + + +
$Ca^{2+}$ (500 μM)


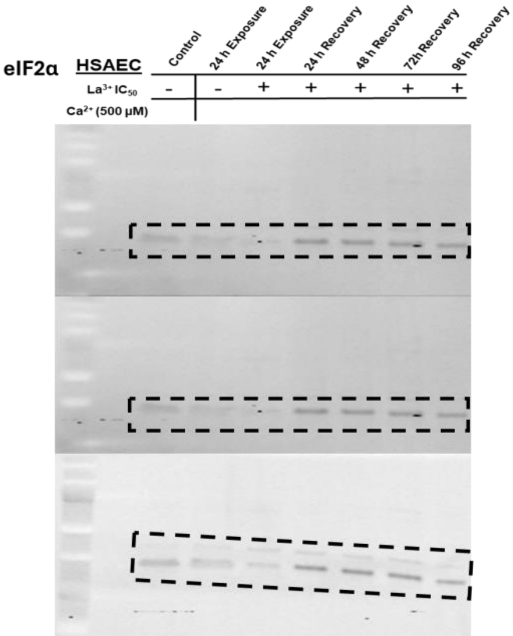

eIF2α
HSAEC
Control
24 h Exposure
24 h Exposure
24 h Recovery
48 h Recovery
72h Recovery
96 h Recovery
$La^{3+}$ $IC_{50}$ - - + + + + +
$Ca^{2+}$ (500 μM)

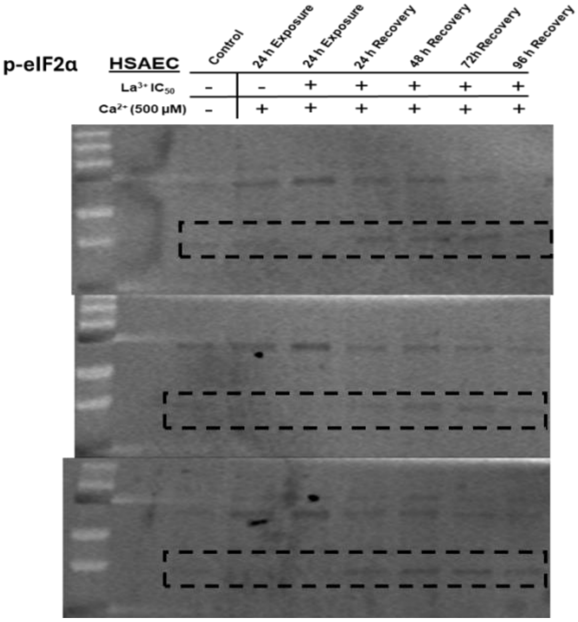


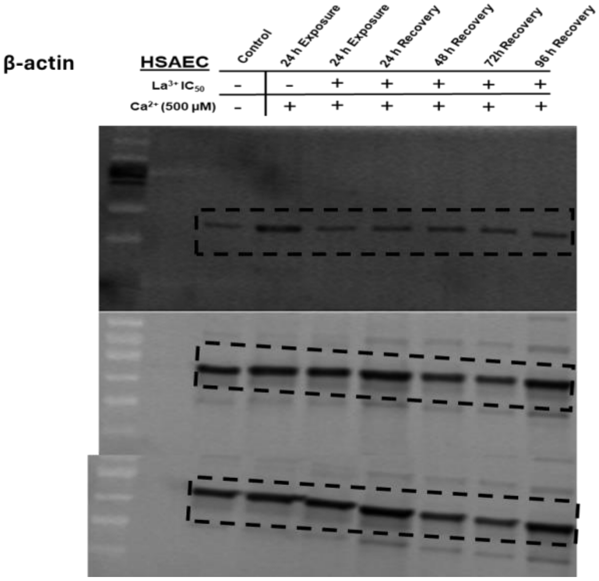


**Figs. 4A and 4C**

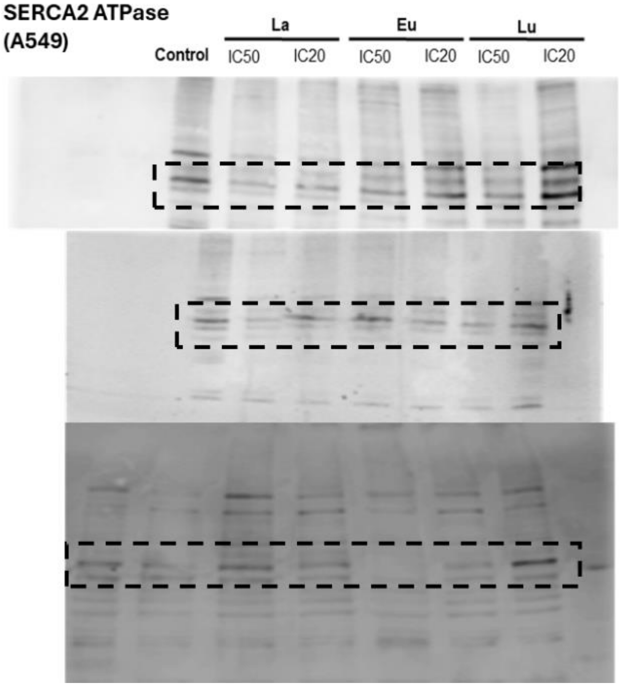


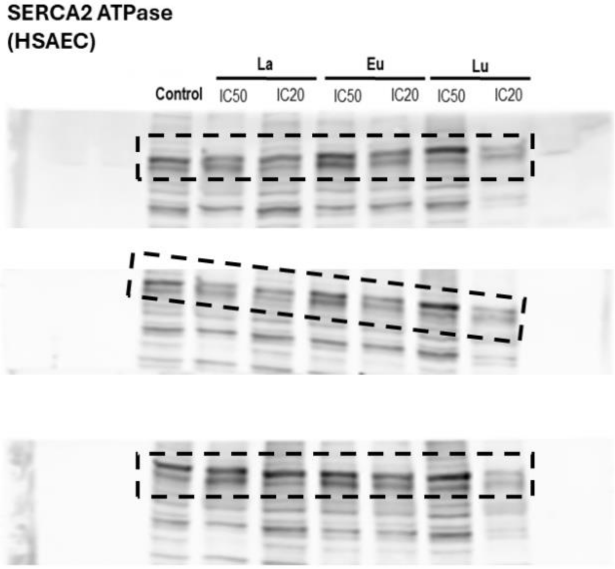

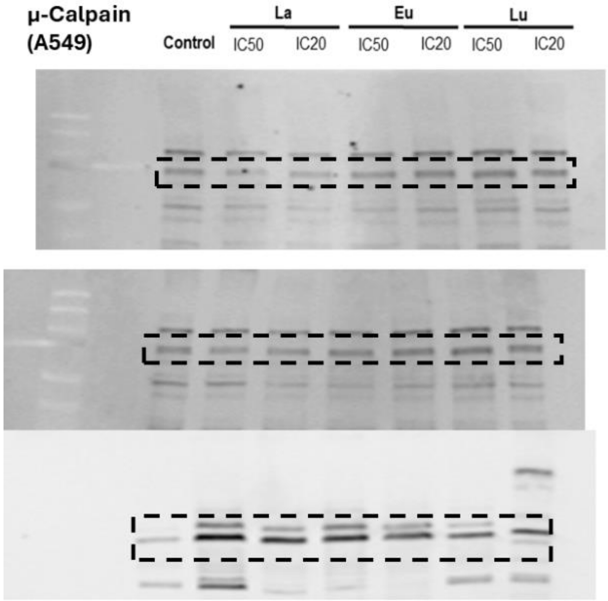

μ-Calpain (A549)
Control
La
IC50
IC20
Eu
IC50
IC20
Lu
IC50
IC20


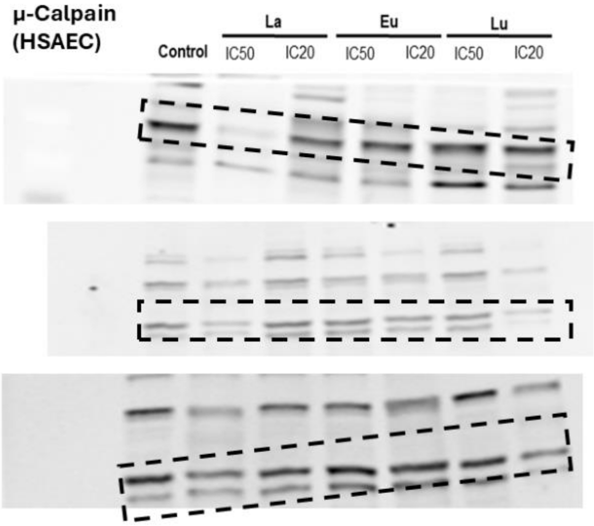

μ-Calpain (HSAEC)
Control
La
IC50
IC20
Eu
IC50
IC20
Lu
IC50
IC20


**Fig. 5A**

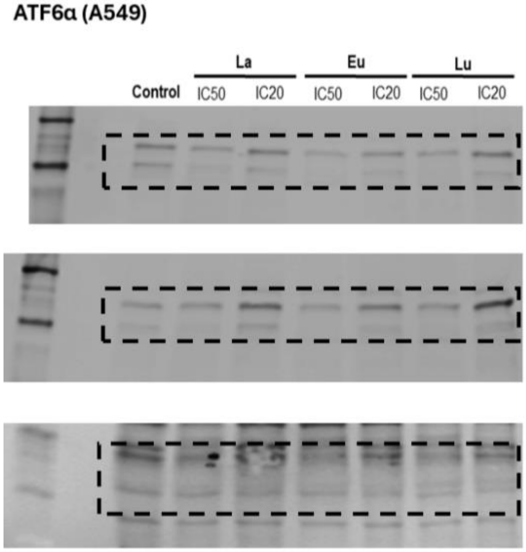

ATF6α (A549)
Control
La
IC50
IC20
Eu
IC50
IC20
Lu
IC50
IC20


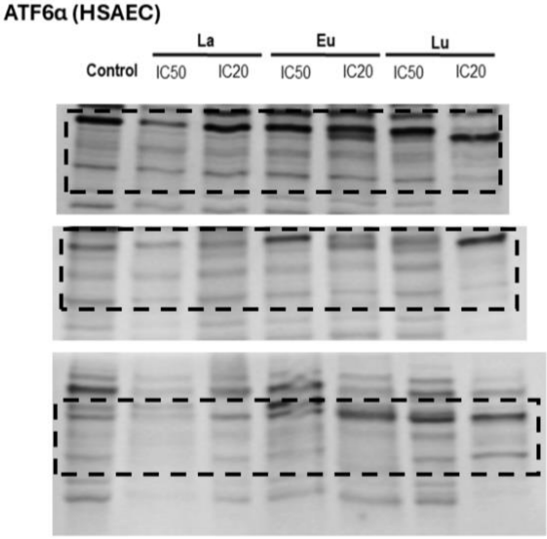

ATF6α (HSAEC)
Control
La
IC50
IC20
Eu
IC50
IC20
Lu
IC50
IC20

**Fig. 5C**

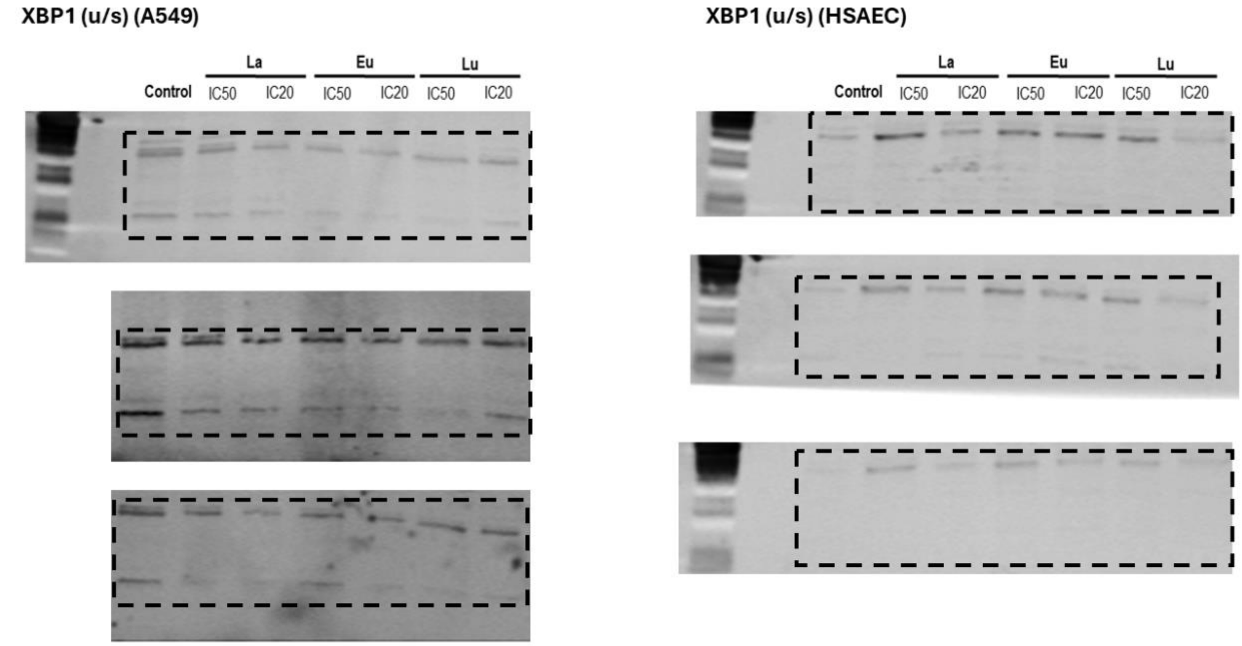

XBP1 (u/s) (A549)
La
Eu
Lu
Control
IC50
IC20
IC50
IC20
IC50
IC20
XBP1 (u/s) (HSAEC)
La
Eu
Lu
Control
IC50
IC20
IC50
IC20
IC50
IC20


**Fig. 6A**

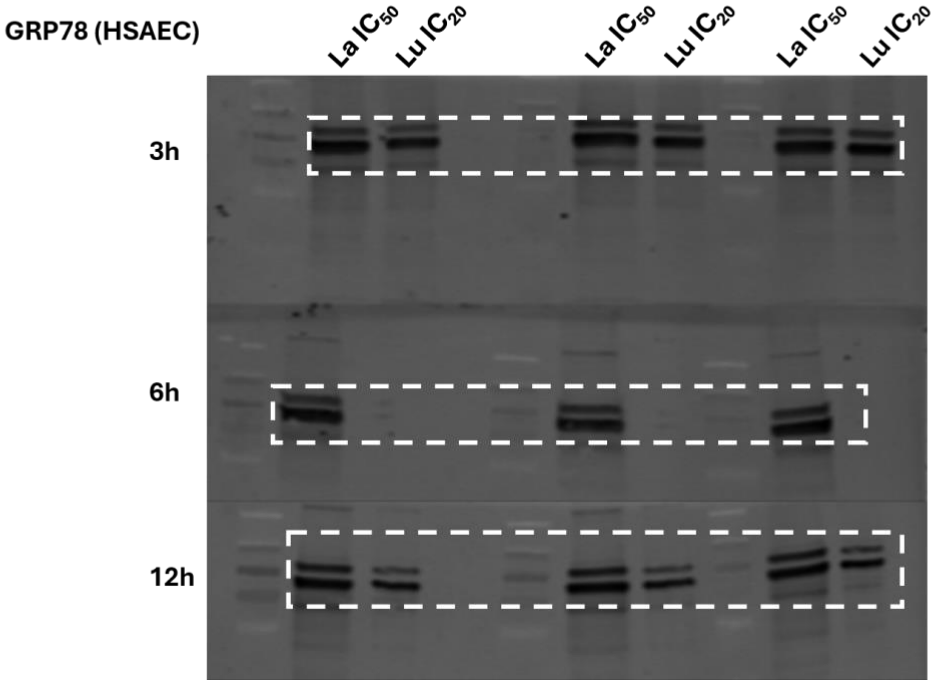

GRP78 (HSAEC)
La $IC_{50}$
Lu $IC_{20}$
La $IC_{50}$
Lu $IC_{20}$
La $IC_{50}$
Lu $IC_{20}$
3h
6h
12h

**Fig. 6B**

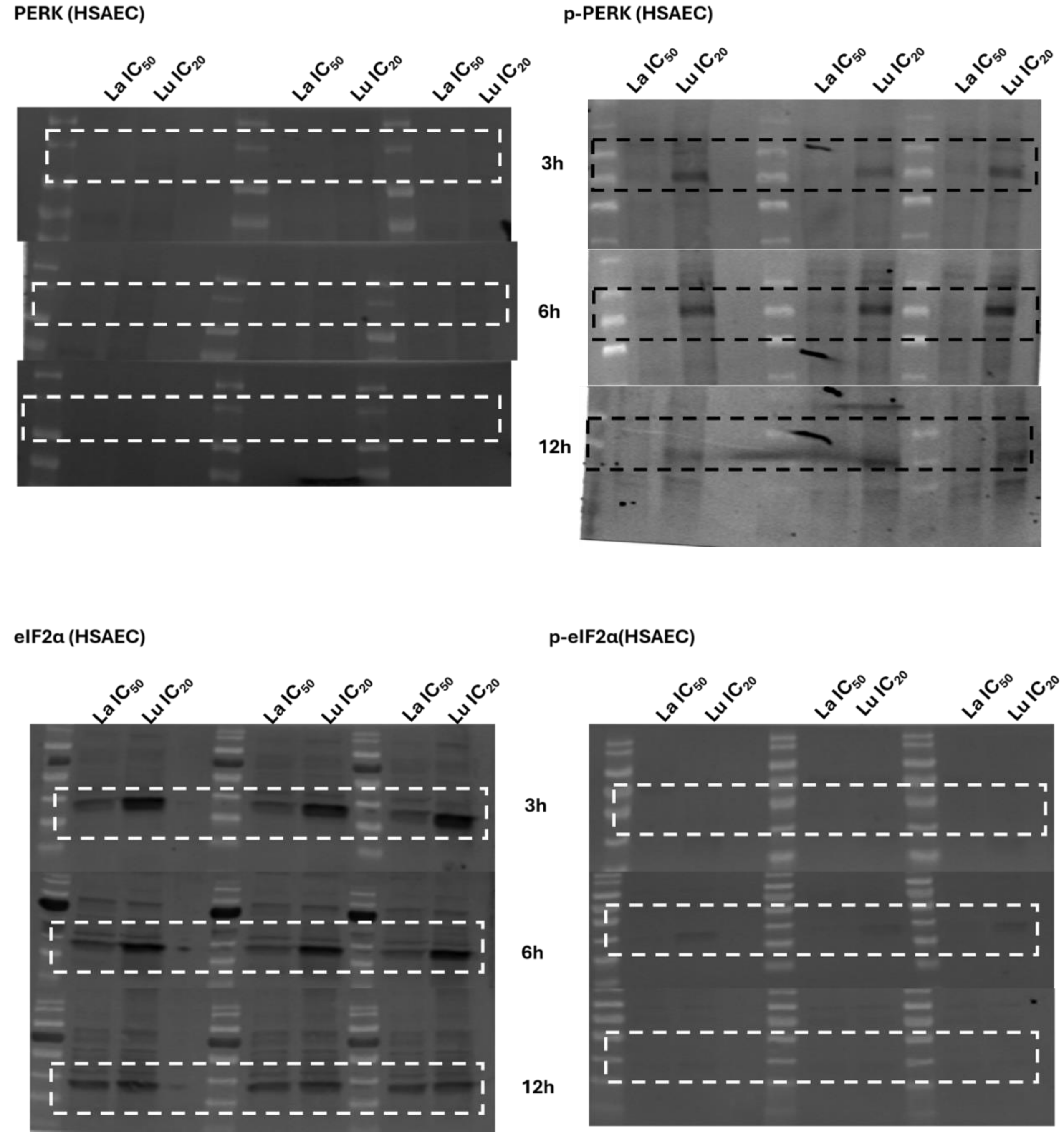


PERK (HSAEC)
La $IC_{50}$
Lu $IC_{20}$
La $IC_{50}$
Lu $IC_{20}$
La $IC_{50}$
Lu $IC_{20}$
p-PERK (HSAEC)
La $IC_{50}$
Lu $IC_{20}$
La $IC_{50}$
Lu $IC_{20}$
La $IC_{50}$
Lu $IC_{20}$
3h
6h
12h
eIF2α (HSAEC)
La $IC_{50}$
Lu $IC_{20}$
La $IC_{50}$
Lu $IC_{20}$
La $IC_{50}$
Lu $IC_{20}$
p-eIF2α(HSAEC)
La $IC_{50}$
Lu $IC_{20}$
La $IC_{50}$
Lu $IC_{20}$
La $IC_{50}$
Lu $IC_{20}$
3h
6h
12h

**CHOP (HSAEC)**

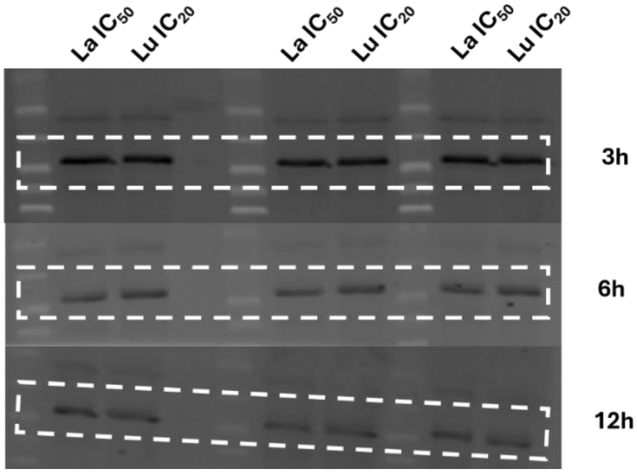


**β-actin (HSAEC)**

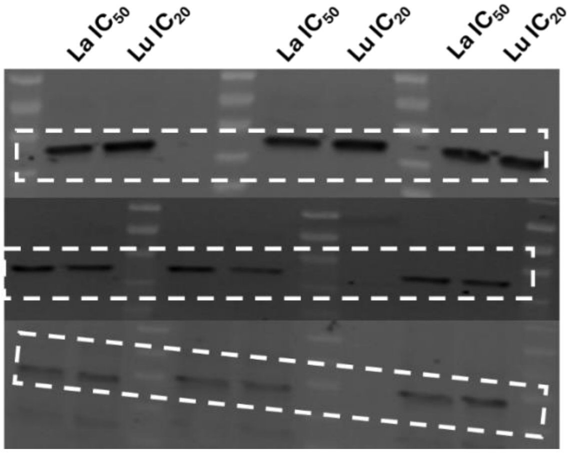


**Fig. 6C**

**XBP1(u/s) (HSAEC)**

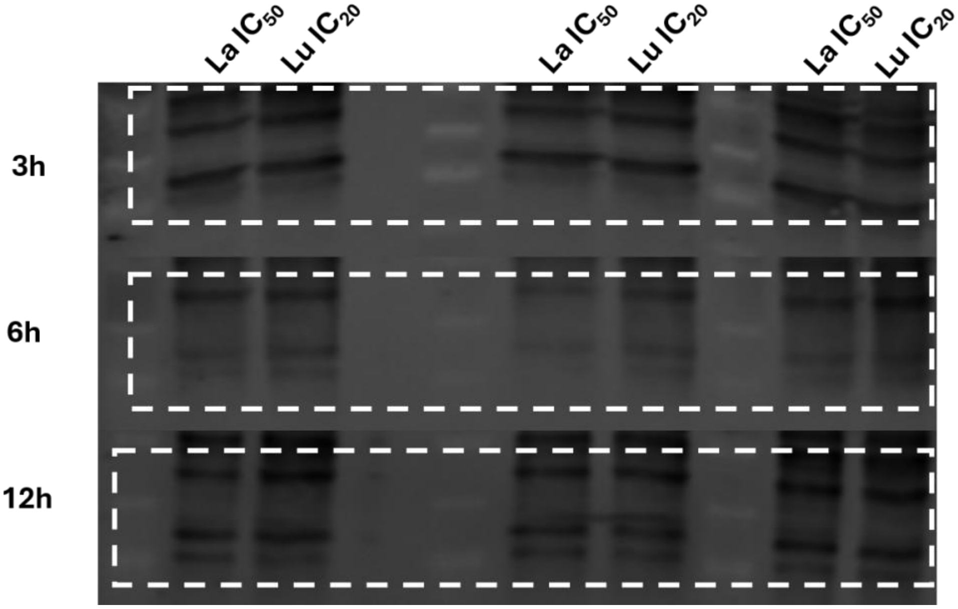

**Fig. S3**

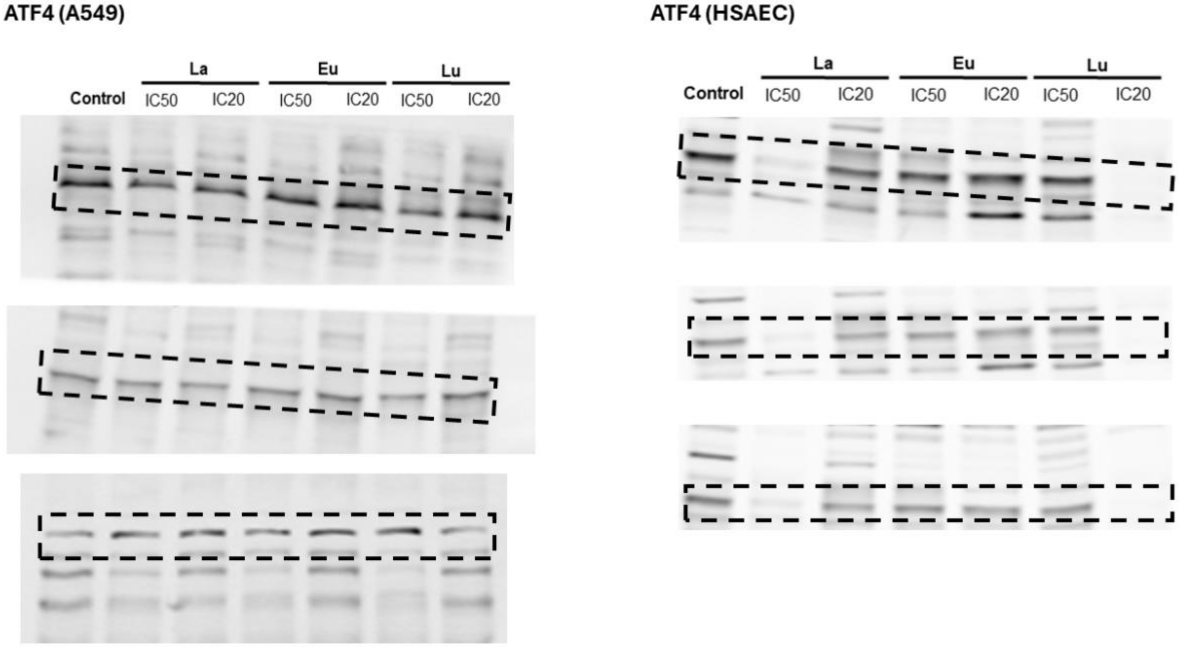


ATF4 (A549)
La
Eu
Lu
Control
IC50
IC20
IC50
IC20
IC50
IC20
ATF4 (HSAEC)
La
Eu
Lu
Control
IC50
IC20
IC50
IC20
IC50
IC20
